# Reducing to keep using: plants can restrict transpiration and still nearly deplete root-zone water reserves

**DOI:** 10.64898/2026.12.20.775545

**Authors:** Bnaya Hami, Assaf Hurwitz, Adi Yaaran, Ohad Barkan, Elazar Volk, Menachem Moshelion

## Abstract

- Stomatal closure is widely assumed to conserve soil water for later use, but it may instead regulate the progressive exploitation of the available root-zone water supply.
- We combined continuous whole-plant water-balance phenotyping, substrate-specific water-retention analysis, and a tomato line with reduced guard-cell responsiveness to abscisic acid (ABA) to distinguish regulation of water-use rate from preservation of extractable root-zone water.
- Among plants with a detectable breakpoint, wild-type plants began to reduce transpiration in wetter soil than the ABA-insensitive line in the growth room. The growth-corrected analysis showed the opposite pattern in greenhouse sand. No genotype difference was detected in greenhouse potting soil. After the breakpoint, midday transpiration declined more steeply with increasing pF in wild-type plants than in the ABA-insensitive line.. Wild-type plants showed less dehydration and recovered a larger fraction of their pre-deficit daily transpiration after rewatering. Tomato plants continued to transpire at highly negative estimated soil water potentials. Daily transpiration in M82 closely matched nightly irrigation. In a separate M82 experiment, median end-of-day sand water content was below 0.5% by volume in each of five treatments. Across 16 plant types, cumulative transpiration generally matched seven-day water inputs.
- Intact stomatal regulation was compatible with near-complete depletion of root-zone water.

## Introduction

Drought constrains crop productivity because carbon gain depends on continuous water movement through the soil–plant–atmosphere continuum. Classical crop-water frameworks link productivity to water captured for transpiration, its conversion into biomass, and allocation to yield (de Wit, 1958; Tanner & Sinclair, 1983; Passioura, 2006). Under non-limiting conditions, whole-plant transpiration rises with canopy size and atmospheric demand. During soil drying, a point is reached at which the root zone can no longer sustain this potential transpiration trajectory and measured transpiration begins to decline. We refer to this transition as the transpiration breakpoint. Whether its location is governed by a fixed soil-water state or emerges from interactions among substrate hydraulics, root distribution, plant size, and atmospheric demand remains unresolved (Sperry et al., 2002; Koehler et al., 2023). Because the rhizosphere is spatially heterogeneous and hydraulically dynamic, whole-plant uptake integrates water availability and hydraulic resistance across the soil–rhizosphere–root–xylem pathway rather than reflecting a single local measurement (Sack & Holbrook, 2006; Bao et al., 2014; Orman-Ligeza et al., 2018; Vetterlein et al., 2020; Mehra et al., 2023; Holz et al., 2024; Voothuluru et al., 2024; Rickard et al., 2025).

Soil water content (θ) and soil water potential (Ψ_s_) describe different but complementary aspects of root-zone water status. θ quantifies the amount of water stored in the substrate, whereas Ψ_s_ describes its energy status and the hydraulic difficulty of extraction. Their relationship is nonlinear and substrate dependent, as defined by the soil water-retention curve (van Genuchten, 1980; Hillel, 2003; Whalley et al., 2013). Consequently, the same Ψ_s_ can represent different water quantities among substrates, whereas similar θ values can represent different hydraulic states. We therefore used both variables to distinguish stored water quantity from extraction difficulty, without assuming that either defines a universal threshold for transpiration decline across soils.

Stomatal closure is widely interpreted as a means of conserving soil water for later reproductive use. Abscisic acid (ABA) quantitatively regulates stomatal conductance during drying, with its effect depending on drought intensity, atmospheric demand, and genotype (Merilo et al., 2018; Bharath et al., 2021; Li et al., 2021; Kane & McAdam, 2023; Manandhar et al., 2024). An alternative view is that stomatal regulation coordinates the progressive use of the available water supply, allowing plants to exploit most accessible water without incurring an excessive physiological cost. A decline in transpiration can therefore represent two different outcomes: preservation of a substantial unused root-zone reserve, or controlled depletion in which stomata pace water use while accessible water continues to be extracted. We asked whether plants continue to use even small water inputs after severe drying and how quickly and fully transpiration recovers after rewatering. Distinguishing water preservation from controlled exploitation therefore requires following both whole-plant flux and root-zone depletion after transpiration first begins to decline (Zaman-Allah et al., 2011; Vadez et al., 2023).

We tested these alternatives using continuous whole-plant water-relations phenotyping and substrate-specific water-retention analysis in two tomato (*Solanum lycopersicum*) genotypes: M82 and a guard-cell-specific ABA-insensitive line (GCabi) generated in the M82 background. This focused genetic comparison allowed us to examine how guard-cell ABA responsiveness affects the onset, progression, and consequences of transpiration decline across contrasting substrates and atmospheric conditions while minimizing broader background differences.

We tested two alternative hypotheses. Under the soil-water-conservation hypothesis, stronger stomatal restriction in M82 was expected to shift the transpiration breakpoint towards wetter soil, reduce post-breakpoint substrate depletion, and leave a measurable unused root-zone water pool under standardized daily supply. Under the controlled-water-exploitation hypothesis, water supplied after the breakpoint was expected to remain extractable and to be used nearly completely during the following day, even after severe drying, whereas stronger regulation in M82 was expected to pace post-breakpoint flux, limit dehydration severity, and preserve transpiration recovery after rewatering. Here, accessible root-zone water refers operationally to water within the rooted pot that can be extracted during the following daytime period under the prevailing substrate, atmospheric, and plant hydraulic conditions; it is not a fixed amount defined solely by θ or Ψs. Independent fixed-irrigation experiments tested whether M82 left a substantial residual water pool and whether end-of-day sand water content differed between M82 and GCabi. A survey of 16 plant types tested whether cumulative transpiration matched the water supplied over a seven-day period under controlled pot conditions.

## Materials and Methods

The methods described below provide a concise overview of the experimental design, measurements, and analyses used in this study. Full technical details, including transformation procedures, primer sequences, equations, sensor descriptions, irrigation algorithms, and statistical implementation, are provided in the Supporting Information (Methods S1).

### Plant material and GCabi validation

Tomato cultivar M82 (*Solanum lycopersicum*) was used as the wild-type (WT) reference genotype and as the genetic background for the guard-cell-specific ABA-insensitive line, GCabi. We used T3 and T4 plants of line GCabi16 for the drought and recovery experiments. GCabi plants express the dominant-negative *abi1-1* allele under the KST1 guard-cell promoter (Kelly et al., 2017), thereby impairing ABA-induced stomatal closure in guard cells. PCR confirmed the presence of the *abi1-1* transgene in GCabi16 (Fig. S1A). We assessed *abi1-1* transcript abundance by reverse-transcription quantitative PCR (RT-qPCR) in all three lines (Fig. S1B). We selected GCabi16 on the basis of its reduced stomatal responsiveness to ABA (Fig. S1C) and the relatively vigorous appearance of its plants. We compared ABA responses across three independent GCabi lines and M82 and examined shoot dry mass at harvest in a separate irrigated greenhouse trial (Fig. S1C,D). Stomatal aperture assays and leaf-level stomatal conductance measurements further characterised the ABA response of GCabi16 (Fig. 1).

**Figure 1.**
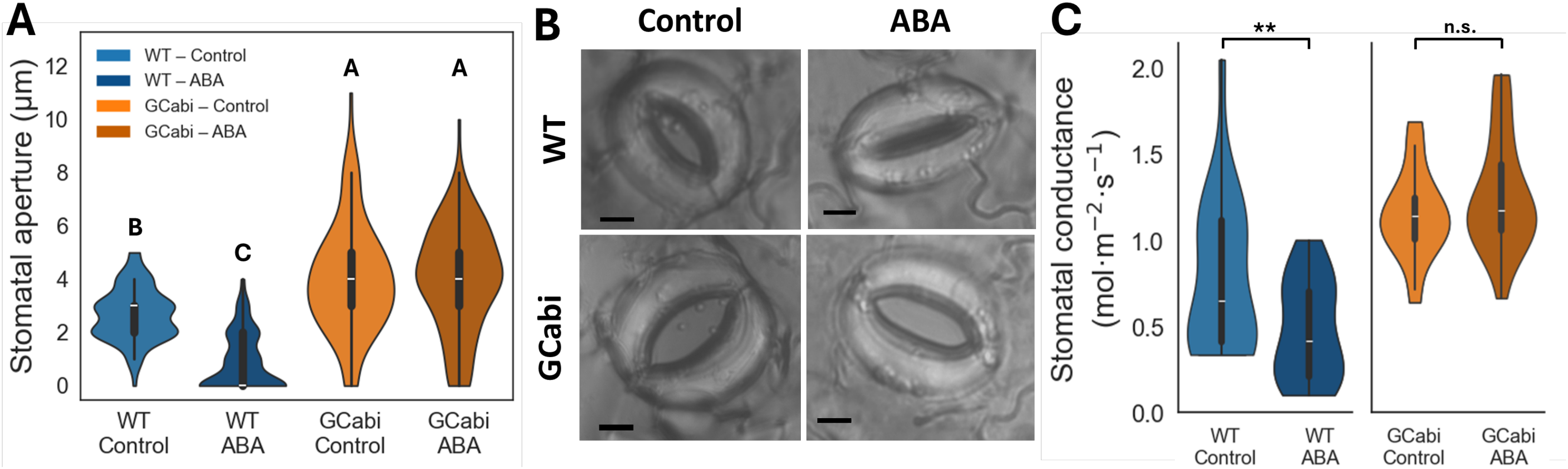
Reduced abscisic acid (ABA) responsiveness of stomata in the guard-cell ABA-insensitive tomato line (GCabi) in aperture and leaf-conductance assays. (A) Stomatal aperture measured in epidermal peels from wild-type (WT) and GCabi leaves under control and ABA treatment. Epidermal peels were incubated in stomatal opening solution and then treated with either 10 µM ABA or the corresponding solvent control for 1 h. Violin plots show the distribution of individual stomatal aperture measurements (µm). A total of 95, 180, 115, and 144 stomata were analyzed for WT control, WT ABA, GCabi control, and GCabi ABA, respectively, from four biological replicates per genotype. Different letters indicate statistically significant differences among groups (Tukey’s HSD, α = 0.05). (B) Representative bright-field microscopy images of stomata from WT and GCabi epidermal peels under control and ABA-treated conditions. Scale bars, 5 µm. (C) Leaf-level stomatal conductance measured with an LI-600 porometer in WT and GCabi plants following foliar application of control solution or 50 µM ABA. Measurements were performed 2 h after spraying, after the spray solution had dried, at approximately 11:00 (±6 min). Violin plots show stomatal conductance values (mol m⁻² s⁻¹). Each genotype × treatment combination included four biological replicates, with six technical measurements per plant. Statistical comparisons between control and ABA treatments were performed separately within each genotype using t-tests based on biological replicate means. Asterisks indicate significant ABA effects within genotype; n.s., not significant.

### Experimental systems and plant phenotyping

Experiments were conducted at the Hebrew University of Jerusalem, Rehovot, Israel, in a semi-controlled greenhouse and a controlled growth room (Fig. S2). Plants were grown in 4-L pots containing either potting soil or coarse sand (each pot was filled with 3.5 L of substrate) and monitored using the PlantArray gravimetric lysimeter platform, which records pot weight continuously and enables plant-specific irrigation control. Photosynthetic photon flux density (PPFD), air temperature, relative humidity, and barometric pressure were recorded in parallel. Vapor pressure deficit (VPD) was calculated from air temperature and relative humidity.

### Whole-plant water-use variables

Transpiration rate was calculated from changes in pot weight at 3-min intervals, and daily transpiration was calculated as cumulative daytime water loss. Midday transpiration rate (Tr_midday_) was calculated from measurements collected between 13:00 and 13:57. The canopy stomatal conductance index (GS_c_) was calculated by normalizing transpiration rate to calculated plant fresh mass and atmospheric evaporative demand; it was used to compare canopy conductance after accounting for plant size and vapor pressure deficit. Calculated volumetric water content (CVWC) was derived from lysimeter weight as CVWC = (W_t_ − W_tare_)/(ρ × V_sub_), where W_t_ is the total system mass, W_tare_ is the constant tare entered at setup, ρ is the assumed water density (1 g cm^−3^), and V_sub_ is the substrate volume entered in the platform software (3,500 cm^3^ in both experiments, as detailed in Methods S1). CVWC provided a continuous, plant-specific estimate integrated over the entire pot. Because the tare remained constant, any increase in plant fresh mass after setup was counted as substrate water. To assess the effect of plant growth on breakpoint location and post-breakpoint slopes, we recalculated CVWC and pF after subtracting the estimated gain in plant fresh mass from the total system mass (Methods S1). Because late-stage gravimetric estimates may include water loss from dehydrating plant tissues, soil water potentials derived from CVWC are described as lysimeter-derived soil-water-potential estimates where relevant.

### Soil substrates and water-retention curves

Soil water-retention curves were determined for potting soil and sand using the HYPROP 2 system and fitted with the van Genuchten model. The fitted substrate-specific relationships were used to convert lysimeter-derived CVWC to soil matric potential. Soil water potential was also expressed on the logarithmic pF scale, defined as pF = log_10_|h|, where h is the absolute soil-water pressure head in cm H_2_O; higher pF values indicate drier substrate conditions. For Fig. 4, each CVWC-based θ_crit_ was converted to its corresponding Ψ_s_ using the inverse fitted retention relationship. Each pF-based Ψ_s,crit_ was converted to pressure head and then to the corresponding θ using the forward fitted relationship. These projections were performed independently because θ_crit_ and Ψ_s,crit_ were obtained from separate piecewise regressions.

### Independent soil-sensor validation

Volumetric water content was also monitored with 5TE and TEROS 12 sensors, and matric potential with TEROS 21 and TEROS 32 sensors (Fig. S9). These direct point measurements were used for trend verification rather than as the primary breakpoint variable because they were sensitive to local substrate heterogeneity, installation and hydraulic contact, substrate-specific calibration, and sensor generation. In particular, the first-generation TEROS 21 sensor did not resolve the 0 to −10 kPa range and often reported values near −10 kPa under well-watered conditions, whereas the second-generation sensor reported values closer to saturation. Lysimeter-derived CVWC was therefore used as the primary analysis variable because it provided continuous, plant-specific integration of water depletion across the entire pot; the point sensors provided an independent check on drying trends.

### Main drought experiments

The main comparative experiments included WT and GCabi plants exposed to progressive deficit irrigation. In the greenhouse, plants were grown in potting soil or sand; in the growth room, plants were grown in potting soil only. During the deficit phase, a plant-specific feedback algorithm supplied each plant with less water than it had transpired on the previous day, thereby generating gradual soil drying while accounting for differences in absolute plant water use.

### Breakpoint and post-breakpoint analyses

To identify a transpiration breakpoint for each plant, we fitted a two-segment piecewise linear regression of Tr_midday_ against either CVWC or Ψ_s_ expressed on the pF scale, using observations collected from the onset of deficit irrigation. The fitted change point represented the transition from increasing or maximal Tr_midday_ to declining Tr_midday_. Its x-coordinate was defined as θ_crit_ for the CVWC-based fit or Ψ_s,crit_ for the pF-based fit, and its y-coordinate represented Tr_midday_ at the breakpoint. Pre-breakpoint and post-breakpoint slopes, θ_crit_ or Ψ_s,crit_, and Tr_midday_ at the breakpoint were extracted for genotype comparisons using plant-level fitted parameters as the units of replication. The two segments were labelled pre- and post-breakpoint according to their order in time. Comparisons of fitted parameters included only plants with a detectable breakpoint that met the quality criteria in Methods S1. Subsequent analyses examined post-breakpoint transpiration dynamics, lysimeter-derived soil water potential, previous-night irrigation, daily transpiration, and normalized morning transpiration-rate acceleration.

### Recovery after rewatering

Recovery was assessed after plants reached a stable low-transpiration phase during progressive deficit irrigation. In the growth-room experiment, plants were maintained under extended severe drought for either 3 or 7 additional days before rewatering. In the growth room, recovery was expressed as the daily transpiration reached within one week of rewatering, as a percentage of the maximum pre-deficit daily transpiration. Shoot fresh weight, dry weight, and shoot water content were measured destructively before rewatering in a parallel subset from the same genotype × drought-duration treatments. In the greenhouse experiment, recovery was assessed over four days after rewatering, and the same traits were measured at the end of this period on the plants used for the recovery analysis.

### Fixed-irrigation experiments in tomato

To test whether plants with intact ABA-mediated stomatal regulation retained or depleted water supplied each day, M82 WT plants were transferred after an initial unrestricted-irrigation phase to fixed nightly irrigation treatments ranging from 100 to 540 mL night⁻¹. Mean daily transpiration over days 26–39 was compared with the preceding nightly irrigation input (Fig. 8A, inset). Day 31 was used to illustrate the diurnal transpiration pattern (Fig. 8B). Recovery was quantified as the slope of the increase in daily transpiration over the first four days after rewatering (Fig. 8C). We measured end-of-day sand water content in two additional experiments. In the first, M82 plants received 150, 75, or 50 mL night⁻¹, or irrigation was withheld for one night (0) or three consecutive nights (0L) (Fig. 8D). In the second, M82 and GCabi plants received 100, 250, or 400 mL night⁻¹ or were maintained under well-watered conditions (Fig. 8E). We processed every pot separately, sieving its entire contents to remove the roots and collecting all the sand in a wide aluminium tray. We weighed the moist sand, spread it across the tray, and dried it at 105 °C for three days, until two consecutive weighings gave the same mass. We converted the difference between moist and dry sand mass to water volume using a water density of 1 g cm⁻³ and divided this water volume by the total volume of sand in that pot to obtain volumetric water content (cm³ cm⁻³).

### Multi-species fixed-irrigation survey

To test whether the relationship between transpiration and water input extended beyond tomato, we grew 16 phylogenetically and functionally diverse plant types together on three greenhouse benches, using either potting soil or sand (Fig. 9). Plants were first maintained under non-limiting irrigation and then shifted to fixed nightly irrigation levels selected according to their transpiration capacity. For each pot, we calculated Usage as cumulative transpiration over seven consecutive days of stable fixed irrigation divided by the total water added to that pot over the corresponding seven nights. The water added each night was estimated from the difference between the following morning’s and previous evening’s reference weights (Fig. 9). Values close to one indicate that transpiration approximately matched the total input over the seven-day window. The ratio does not distinguish water sources, and values above one may reflect water stored previously in the substrate or plant. For each plant type and substrate with recovery data, we subtracted the plant-type-specific irrigation reference from mean daily transpiration across pots over four consecutive recovery dates and divided the difference by the three-day interval (Methods S1, Table S4). We report this transpiration recovery rate descriptively because it was not normalized for plant size.

### Statistical analysis

Statistical analyses were performed using JMP Pro 19 and Python. Comparisons of genotype means used two-sided t-tests, with Welch’s correction when variances were unequal. Breakpoint detection frequencies in greenhouse sand were compared using Fisher’s exact test (Methods S1). Multiple-group comparisons used one-way analysis of variance (ANOVA) followed by Tukey–Kramer honestly significant difference (HSD) post hoc comparisons. Regression analyses, breakpoint fitting, confidence intervals, and data processing were performed in Python. For relationships between irrigation and transpiration, R² described goodness of linear fit, whereas the fitted slope and the transpiration-to-irrigation ratio described proximity to proportional daily use. In the multi-species survey, 95% confidence intervals for mean Usage were calculated separately for each plant type and substrate using the t distribution with n − 1 degrees of freedom, where n was the number of pots (Table S4). Statistical significance was assessed at α = 0.05.

## Results

ABA reduced mean leaf stomatal conductance by 73.9% in M82 and by 3.0–15.5% in the three GCabi lines (Fig. S1C). The ABA-induced decrease was smaller in each GCabi line than in M82 (adjusted P = 0.021–0.039). It did not differ significantly among the three GCabi lines (P = 0.586). In the irrigated treatment of a greenhouse trial, all three lines had lower shoot dry mass at harvest than M82 (adjusted P < 0.001 for each comparison, Fig. S1D). Leaves generally developed well, although individual leaves or parts of a leaf occasionally wilted during the day even in well-watered GCabi plants. Some affected tissue subsequently dried out and died, which may have contributed to the lower shoot dry mass.

We then examined the ABA response of GCabi16 in more detail. ABA strongly reduced stomatal aperture in WT epidermal peels, whereas aperture in ABA-treated GCabi stomata was similar to that in untreated GCabi controls (Fig. 1A, B). Under control conditions, GCabi also showed larger stomatal apertures than WT. Foliar ABA application likewise reduced leaf stomatal conductance in WT but not in GCabi (Fig. 1C). These responses confirmed impaired guard-cell ABA responsiveness in GCabi and established the contrasting stomatal phenotype used in the drying experiments.

Progressive drying was examined in a controlled growth room with potting soil and in a semi-controlled greenhouse with potting soil and sand. Following a non-limiting irrigation phase, plant-specific feedback deficit irrigation generated gradual soil drying. The growth room had a fixed photosynthetic photon flux density cycle and a narrow vapor pressure deficit range, whereas greenhouse radiation and evaporative demand fluctuated more broadly (Fig. 2A, G). Peak daily transpiration was higher in greenhouse potting soil than in growth-room potting soil (Fig. 2B, H). Within each environment and substrate, WT generally had higher absolute daily transpiration, associated with greater calculated plant fresh weight (CPW), whereas GCabi had a higher canopy stomatal conductance index (GS_c_) after normalization for plant size and evaporative demand (Fig. 2C, D, I, J). Direct measurements likewise showed higher stomatal conductance per unit leaf area in GCabi16 than in M82 after ABA treatment (Fig. S1C).

**Figure 2.**
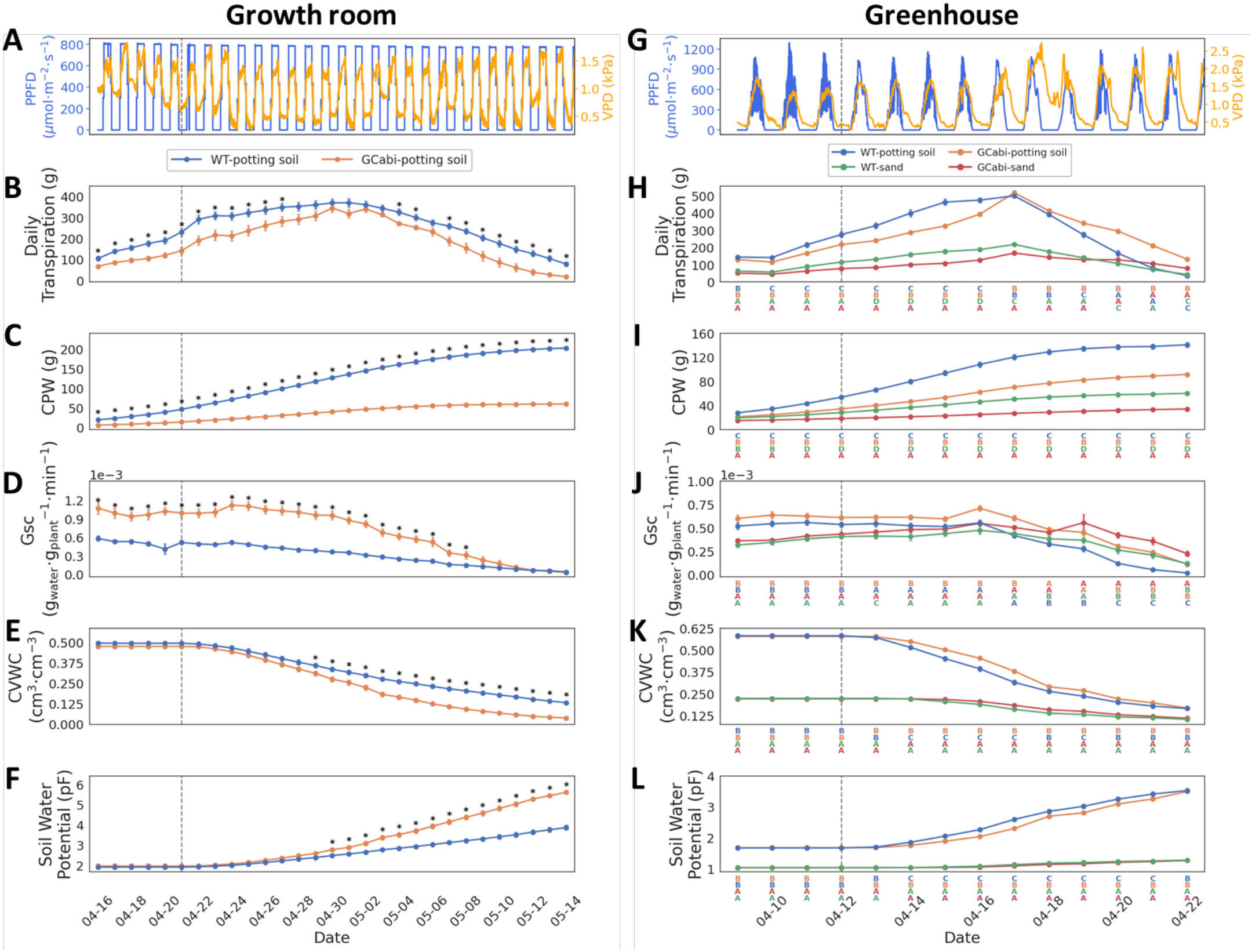
Environmental conditions and physiological trajectories of wild-type (WT) and guard-cell abscisic acid-insensitive (GCabi) tomato plants during progressive deficit irrigation. (A–F) Growth-room experiment in potting soil. (A) Photosynthetic photon flux density (PPFD) and vapor pressure deficit (VPD), (B) daily transpiration, (C) calculated plant fresh weight (CPW), (D) canopy stomatal conductance index (GSc), (E) calculated volumetric water content (CVWC), and (F) soil water potential expressed on the logarithmic pF scale. (G–L) Greenhouse experiment in potting soil and sand. (G) PPFD and VPD, (H) daily transpiration, (I) CPW, (J) GSc, (K) CVWC, and (L) soil water potential expressed on the logarithmic pF scale. Plant data are shown as means ± SEM. In the growth room, n = 11 for WT and n = 10 for GCabi. In the greenhouse, sample sizes were n = 24 for WT in potting soil, n = 24 for WT in sand, n = 29 for GCabi in potting soil, and n = 27 for GCabi in sand. Dashed grey lines indicate the onset of the dehydration treatment. In panels B–F, asterisks indicate significant differences between WT and GCabi on a given date based on two-sided t-tests (P < 0.05). In panels H–L, different letters indicate significant differences among the four genotype–substrate groups on a given date based on one-way ANOVA followed by Tukey–Kramer HSD comparisons (α = 0.05).

Drying trajectories differed among environments and substrates. In the growth room, GCabi reached lower calculated volumetric water content (CVWC) and more negative soil water potential (Ψ_s_) estimates than WT, consistent with stronger late-stage dehydration of the soil–plant system (Fig. 2E, F). In the greenhouse, substrate effects predominated: potting soil and sand followed distinct CVWC and Ψ_s_ trajectories, whereas genotype differences in final substrate water status were smaller within each substrate (Fig. 2K, L). Direct in situ sensors broadly confirmed the expected drying trends (Fig. S9). They were used as an independent validation layer rather than as the primary breakpoint input because their local readings varied with sensor type and generation, substrate-specific calibration, installation, hydraulic contact, and root-zone heterogeneity. By contrast, lysimeter-derived CVWC provided a continuous, plant-specific estimate integrated over the entire pot system.

Under non-limiting irrigation, whole-plant transpiration scaled with the amount of transpiring leaf tissue. Leaf removal caused a proportional reduction in net daily transpiration (Fig. S7), indicating that canopy size contributed to maximal daily water loss under these conditions. The pre-breakpoint increase in midday transpiration rate (Tr_midday_) was therefore consistent with expanding canopy capacity, whereas the subsequent departure from that increasing trajectory during drying was consistent with emerging root-zone water-supply limitation rather than loss of transpiring tissue.

Because Tr_midday_ is the actual whole-plant water flux that the root zone must supply, it was used as the primary variable for breakpoint analysis; GS_c_ was retained for comparisons normalized to plant size and evaporative demand. Tr_midday_ showed a two-phase response when analyzed against θ or Ψ_s_ (Fig. 3): it initially increased as plants grew and then declined after a plant-specific breakpoint. The soil-water value at this transition was defined as θ_crit_ for the CVWC-based fit or Ψ_s,crit_ for the soil-water-potential-based fit. In the growth room, WT reached the breakpoint at higher θ and less negative Ψ_s_ than GCabi (Fig. 3A, B). The genotype difference in breakpoint pF remained significant after correction for plant fresh-mass gain (P = 0.022, Fig. S10B). Neither analysis detected a genotype difference in breakpoint location in greenhouse potting soil (Figs. 3C,D and S10C,D). Among plants with a detectable breakpoint in greenhouse sand, WT reached the breakpoint at lower θ and higher pF than GCabi. For θ, the genotype comparison gave P = 0.056 in the primary analysis and P = 0.007 after correction. For pF, the corresponding values were P = 0.0498 and P = 0.009 (Figs. 3E,F and S10E,F, Table S2). In greenhouse sand, no breakpoint was detected within the measurement window for 17 of 30 GCabi plants and 1 of 24 WT plants (Methods S1).

**Figure 3.**
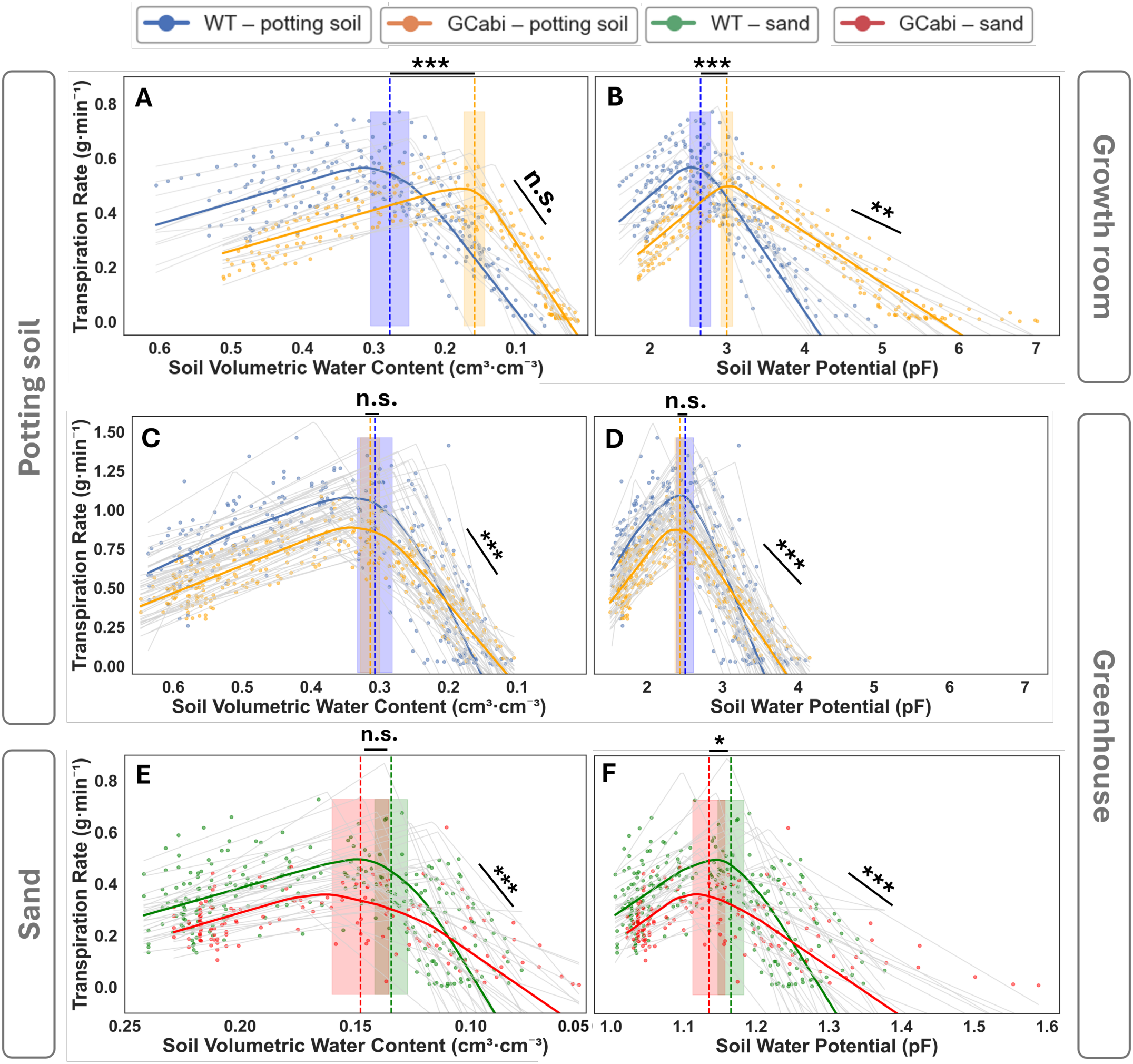
Soil-water thresholds and post-breakpoint transpiration decline in wild-type (WT) and guard-cell abscisic acid-insensitive (GCabi) tomato plants. Piecewise regression analysis of midday transpiration rate (Trmidday) during progressive irrigation deficit as a function of calculated volumetric water content (CVWC, θ, panels A, C and E) or soil water potential expressed on the logarithmic pF scale (panels B, D and F). (A, B) Growth-room potting soil. (C, D) Greenhouse potting soil. (E, F) Greenhouse sand. Points represent individual plant-day observations. Thin grey lines show individual-plant fits, and coloured lines show genotype-specific mean fits. Vertical dashed lines indicate mean breakpoint values (θcrit or Ψs,crit), and shaded bands show their 95% confidence intervals. Symbols above the panels indicate the significance of genotype differences in breakpoint location. Symbols along the descending segments indicate the significance of genotype differences in post-breakpoint slopes. Comparisons were based on plant-level fitted parameters (Tables S1 and S2). Sample sizes were 11 WT and 10 GCabi in the growth room, 25 WT and 31 GCabi in greenhouse potting soil, and 23 WT and 13 GCabi in greenhouse sand. Only plants that met the fitting criteria were included (Methods S1). n.s., not significant. *P < 0.05, **P < 0.01, ***P < 0.001.

**Figure 4.**
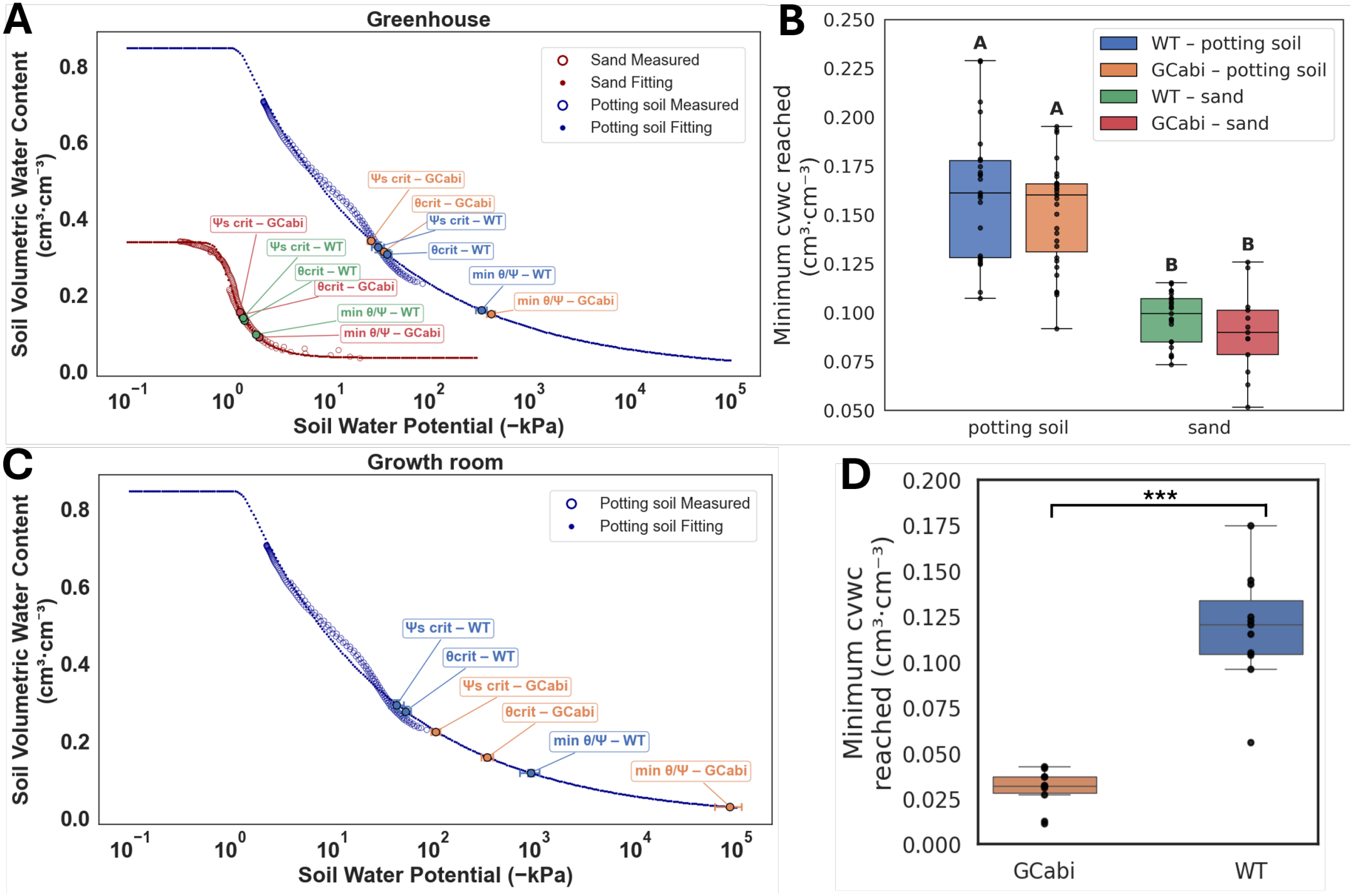
Independent projection of soil-water thresholds and minimum soil-water states onto soil water-retention curves. (A) Greenhouse soil water-retention curves for potting soil and sand. (C) Growth-room soil water-retention curve for potting soil. In A and C, open symbols show HYPROP measurements and dotted lines show fitted van Genuchten curves. Curve segments beyond the measured range represent extrapolations. Coloured markers show genotype means ± SEM for the projected thresholds and minimum soil-water states. The thresholds θcrit and Ψs,crit were estimated from separate piecewise regressions and projected independently onto the corresponding retention curve. Minimum soil-water states were based on the lowest CVWC reached by each plant during dehydration and the corresponding soil water potential estimated from the fitted curve. (B) Minimum calculated volumetric water content (CVWC) in the greenhouse. Different letters indicate significant differences among the four genotype–substrate groups based on Tukey–Kramer HSD comparisons. (D) Minimum CVWC in the growth room. Asterisks indicate a significant difference between WT and GCabi based on a t-test (***P < 0.001). In B and D, black points show individual plant values. Sample sizes were 11 wild-type (WT) and 10 guard-cell abscisic acid-insensitive (GCabi) tomato plants in the growth room, 25 WT and 31 GCabi in greenhouse potting soil, and 23 WT and 13 GCabi in greenhouse sand.

The rate of transpiration decline after the breakpoint revealed a more consistent genotype effect. When Tr_midday_ was plotted against θ, WT showed a significantly steeper post-breakpoint decline than GCabi in greenhouse potting soil and sand, but not in the growth room (Fig. 3A, C, E; Tables S1 and S2). When Tr_midday_ was plotted against Ψ_s_ expressed on the pF scale, however, WT showed a significantly steeper post-breakpoint decline than GCabi in all three conditions (Fig. 3B, D, F). Across all six panels, correcting for plant fresh-mass gain preserved both the direction of the genotype differences in post-breakpoint slopes and which of those differences were significant (Fig. S10).

Figure 4 placed the independently estimated breakpoints and drought end points on the substrate-specific water-retention curves. For each CVWC-based fit, θ_crit_ was paired with its corresponding Ψ_s_ predicted by the fitted retention relationship. For each pF-based fit, Ψ_s,crit_ (reported on the pF scale) was converted to pressure head and paired with the corresponding θ predicted by the same relationship. Because θ_crit_ and Ψ_s,crit_ came from separate piecewise regressions, their projected points were not expected to coincide. In the primary analysis, the breakpoint estimates for both genotypes fell in similar regions of the respective greenhouse water-retention curves. In the growth room, WT breakpoint locations resembled those observed in the greenhouse, whereas GCabi reached its breakpoint at lower θ and more negative estimated Ψs than WT (Fig. 4C). The breakpoint did not mark exhaustion of accessible water: both genotypes continued transpiring and further depleted the substrate. Minimum θ was determined mainly by substrate in the greenhouse, whereas GCabi reached lower minimum θ and more negative Ψ_s_ estimates in the growth room (Fig. 4).

During the post-breakpoint phase, transpiration rate and daily transpiration declined while lysimeter-derived Ψ_s_ estimates became progressively more negative in both genotypes (Fig. 5A, B). WT maintained higher transpiration through most of this phase and had less negative estimated soil water potentials than GCabi. At the end of drying, extrapolating the potting-soil water-retention curve well beyond its measured range gave a mean estimate of approximately −50 MPa for GCabi (Figs. 5B and S3B). Individual GCabi leaves sometimes wilted during the day even in well-watered plants, and leaf drying was visible under drought (Fig. 6). Loss of water from plant tissues would register as substrate water loss in the whole-pot calculation. For example, a loss of 35 g of tissue water would lower calculated substrate water content by 0.010 cm^3^ cm^−3^, making the inferred potential more negative. We could not quantify this contribution, and the extreme estimate is unlikely to represent the actual water potential at the roots.

**Figure 5.**
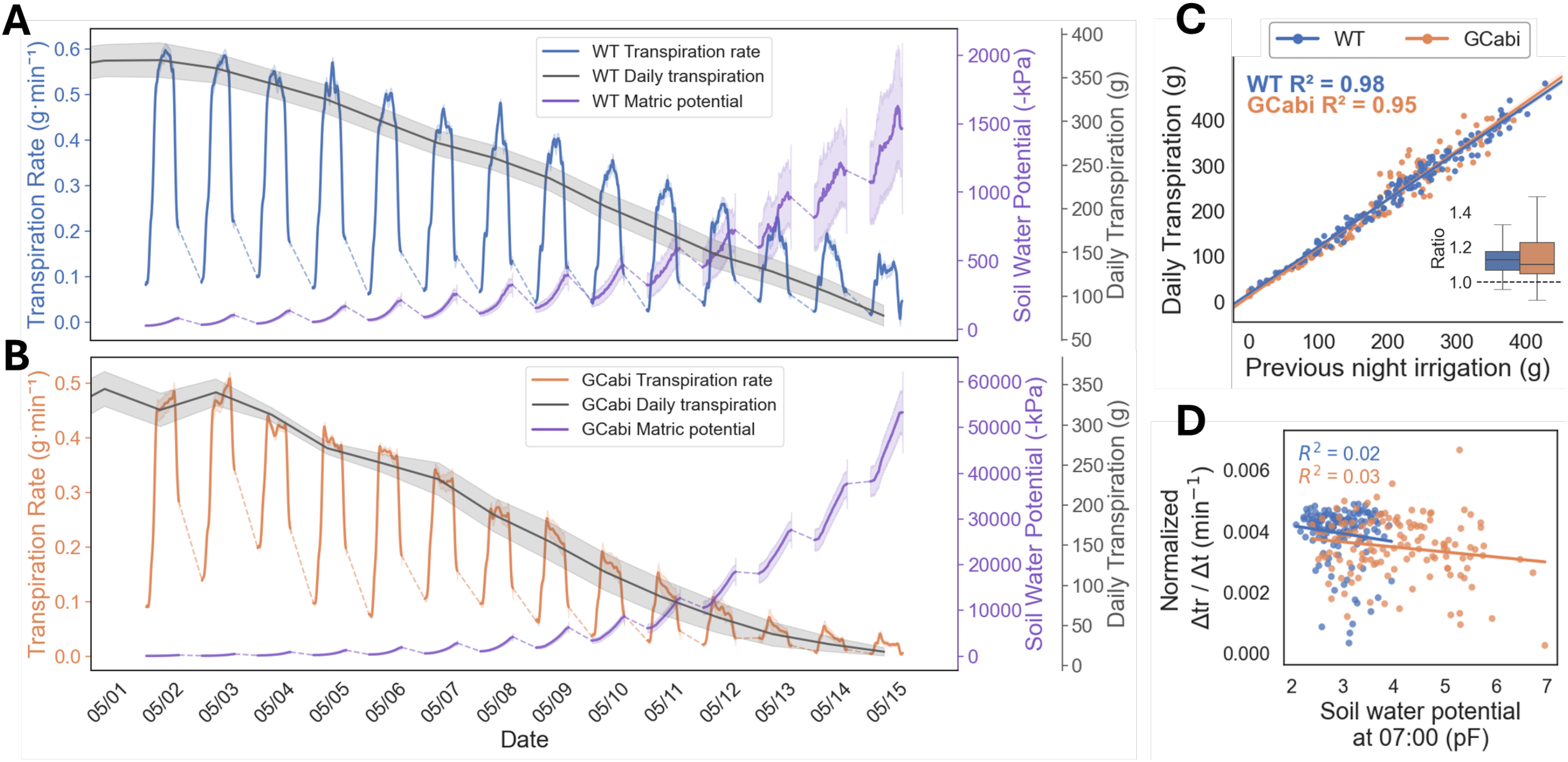
Post-breakpoint dynamics of transpiration and soil water potential and their relationship to previous-night irrigation in the growth-room experiment. (A, B) Transpiration rate, daily transpiration, and estimated soil matric potential after the breakpoint in wild-type tomato plants (WT, A) and the guard-cell abscisic acid-insensitive line (GCabi, B). Transpiration rates are shown for daytime hours only (06:00– 20:00). Data are means ± SEM for 11 WT and 8 GCabi plants. Two of the ten GCabi plants included in Fig. 3 were excluded from these time series because their lowest calculated volumetric water content (CVWC) values required extrapolation beyond the measured range of the water-retention curve (Methods S1). Even after these exclusions, the driest values shown required extrapolation of the retention curve (Fig. S3B). Tissue water loss could make these estimates more negative. The soil matric potential axes have different scales in A and B. (C) Relationship between previous-night irrigation and daily transpiration after the breakpoint. Solid lines show separate linear fits for each genotype. The inset shows the ratio of daily transpiration to previous-night irrigation, with a dashed reference line at 1. (D) Relationship between the normalized morning rate of increase in transpiration and estimated soil water potential at 07:00, expressed as pF. The rate of increase was calculated from 08:00 to 10:30 and divided by the maximum transpiration rate within the same interval. Each point in C and D represents one plant-day.

**Figure 6.**
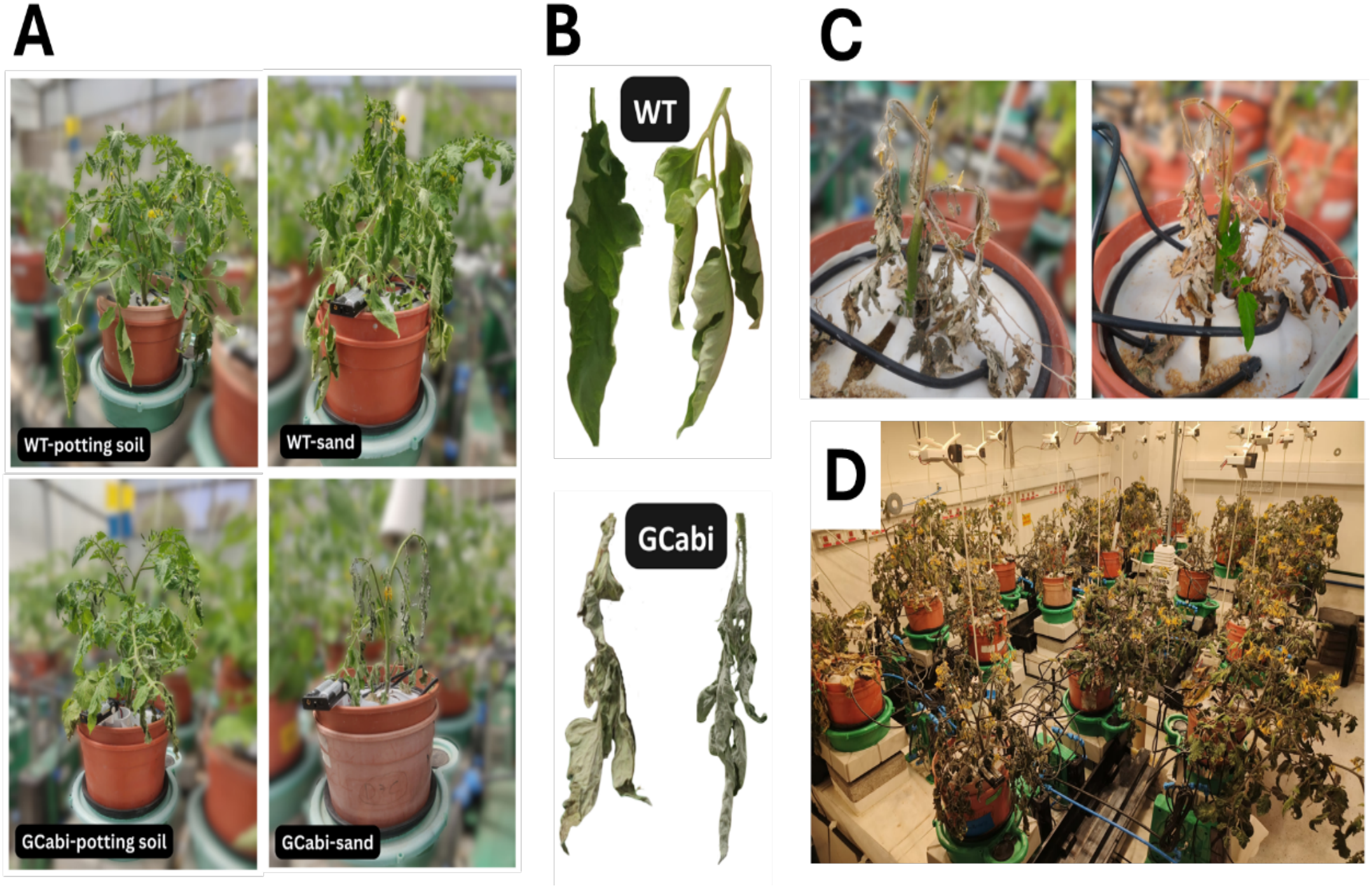
Visual phenotypes of wild-type (WT) and guard-cell abscisic acid-insensitive (GCabi) tomato plants at the end of the drought period. (A) Representative greenhouse-grown WT and GCabi plants in potting soil and sand. (B) Representative detached leaves from greenhouse-grown WT and GCabi plants, showing more pronounced shrivelling and tissue collapse in GCabi. (C) Representative greenhouse-grown GCabi plants in sand, showing extensive shoot drying, with green leaves visible on the plant at right. (D) Overview of plants on the lysimeter platform in the growth room at the end of the drought period.

Despite declining soil-water status, both genotypes retained a pronounced morning rise in transpiration after the breakpoint (Fig. 5A, B). Daily transpiration was linearly associated with previous-night irrigation in WT and GCabi (R^2^ = 0.98 and 0.95, respectively; Fig. 5C). These R^2^ values describe how well the linear model fitted the data; proximity to proportional daily use was evaluated from the fitted relationship and from the transpiration-to-irrigation ratio shown in the inset. The median ratio exceeded one in both genotypes (Fig. 5C, inset), indicating that stored substrate or plant water could also have contributed to daily mass loss. Even as estimated soil water potential declined, daily transpiration tracked the previous night’s irrigation dose, which was based on how much the same plant had transpired the day before.

Transpiration continued to rise during the morning as drying progressed. The normalized rate of this increase, calculated relative to each plant’s maximum transpiration rate in the 08:00–10:30 interval, showed little relationship with estimated soil water potential at 07:00 (WT, R^2^ = 0.02; GCabi, R^2^ = 0.03; Fig. 5D). Severe drying therefore reduced the amount of daily transpiration that could be sustained without abolishing the relative morning activation. The greenhouse experiment showed the same general pattern in both substrates: daily transpiration remained linearly associated with previous-night irrigation in WT and GCabi (WT potting soil, R^2^ = 0.95; GCabi potting soil, R^2^ = 0.75; WT sand, R^2^ = 0.88; GCabi sand, R^2^ = 0.54; Fig. S4).

Near the end of drought, GCabi plants displayed stronger wilting, leaf collapse, and tissue drying than WT (Fig. 6). The growth room imposed lower atmospheric demand and a slower, more prolonged drying trajectory than the greenhouse, allowing severe dehydration to develop. Greenhouse stomatal imprints supported this phenotype: drought induced strong closure in WT, whereas GCabi stomata remained partially open relative to drought-stressed WT (Fig. S5). Impaired guard-cell ABA responsiveness was therefore associated with incomplete stomatal closure and stronger visible dehydration.

We next tested whether this severe dehydration affected transpiration recovery after rewatering (Fig. 7). After plants reached a stable low-transpiration state, subsets were maintained under extended severe drought for an additional 3 or 7 days. WT restored daily transpiration to near pre-deficit levels after both durations, whereas GCabi recovered less after both durations. Mean recovery in GCabi was lower after 7 days than after 3 days, although the two GCabi treatment means did not differ significantly (Fig. 7A, B). The two GCabi groups had lower mean minimum CVWC and lower mean recovery than the WT groups (Fig. 7C). A parallel destructive harvest before rewatering showed lower shoot fresh weight, dry weight, and absolute water content in GCabi (Fig. 7D), showing that the genotype differences in these traits were already present before rewatering.

**Figure 7.**
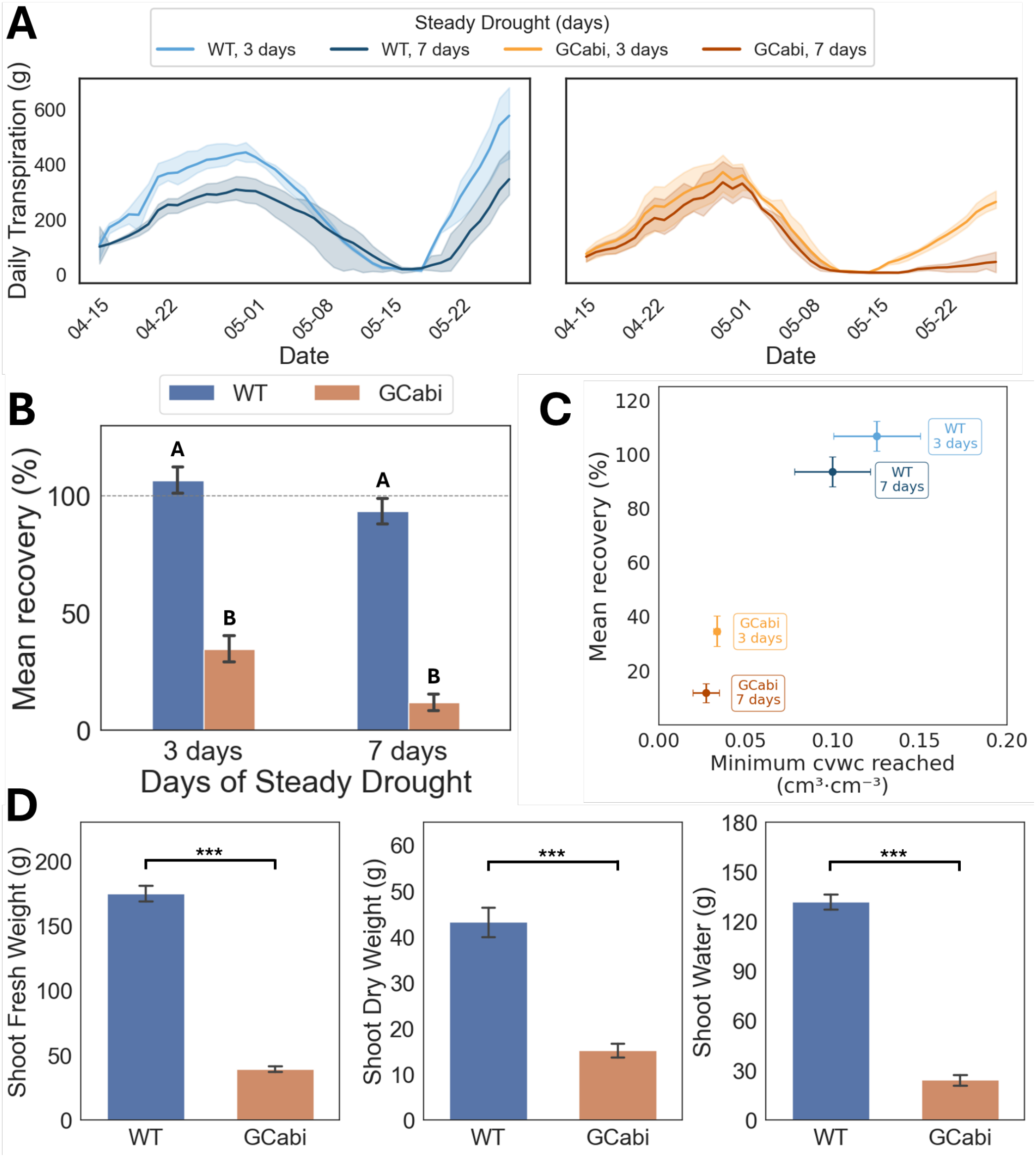
Recovery of transpiration and shoot water status after extended severe drought in the growth-room experiment. The genotypes were wild-type tomato (WT, cv. M82) and the guard-cell abscisic acid-insensitive line (GCabi). (A) Daily transpiration during progressive drought, extended severe drought, and recovery after rewatering. Once transpiration stabilised at a low rate, plants were maintained under severe drought for a further 3 or 7 days before rewatering. Lines and shading show means ± SEM for three plants per genotype and drought duration. (B) Recovery of daily transpiration within one week after rewatering, expressed as a percentage of the maximum daily transpiration before deficit irrigation. The dashed line marks 100% recovery. Different letters indicate significant differences among groups. (C) Mean recovery plotted against mean minimum calculated volumetric water content (CVWC) reached during drought. Each point represents one genotype and drought-duration group. (D) Shoot fresh weight, dry weight, and absolute shoot water content measured in a separate subset of plants harvested before rewatering. Shoot water content was calculated as fresh weight minus dry weight. Bars show means ± SEM for four plants per genotype. ***P < 0.001.

**Figure 8.**
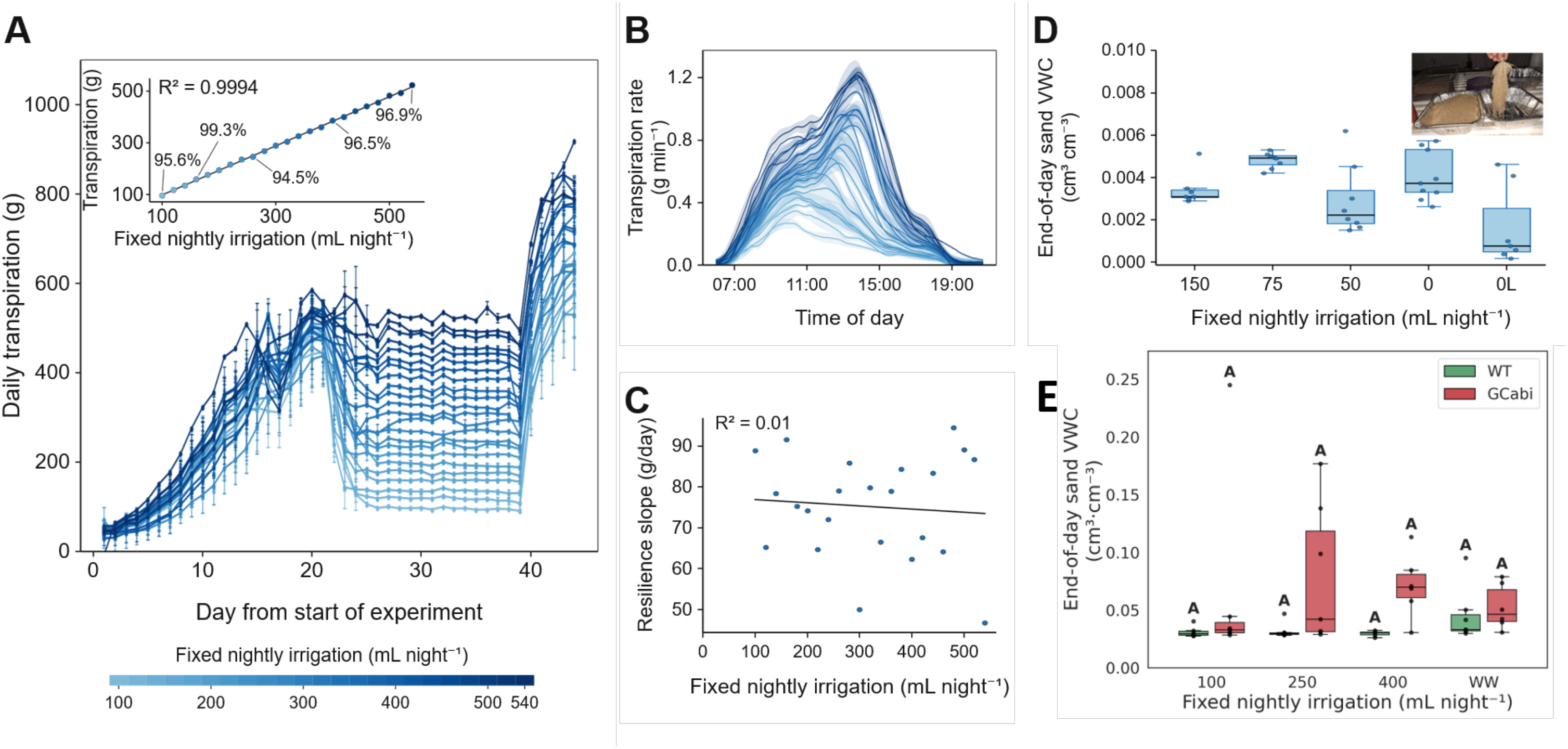
Daily transpiration and end-of-day root-zone water content under fixed irrigation in tomato. (A) Daily transpiration of wild-type (WT) tomato plants, cv. M82, during an initial unrestricted-irrigation phase, after transfer on day 21 to fixed nightly irrigation ranging from 100 to 540 mL night⁻¹, and after rewatering. The inset shows mean daily transpiration over days 26–39 versus nightly irrigation input. The solid line shows the linear regression. Treatment means represented 94.5–99.3% of the corresponding nightly input. (B) Diurnal transpiration rates on day 31. Lines show means and shading indicates the SEM. Colours in A and B indicate nightly irrigation amounts. (C) Slope of daily transpiration over the first four days after rewatering versus the preceding nightly irrigation amount. (D) End-of-day sand volumetric water content (VWC) in a separate M82 experiment with 150, 75 or 50 mL night⁻¹, or with irrigation withheld for one night (0) or three consecutive nights (0L). The respective sample sizes were 7, 8, 8, 9 and 7 pots. The inset shows the root system after the surrounding sand was carefully removed by sieving. Water content was determined from the recovered sand alone. (E) End-of-day sand VWC in a separate experiment with WT and guard-cell abscisic acid-insensitive (GCabi) plants receiving 100, 250 or 400 mL night⁻¹ or maintained under well-watered conditions (WW). Points represent individual plants (n = 53 in total). Boxes show the median and interquartile range. Groups sharing a letter did not differ significantly (Tukey–Kramer, α = 0.05). In D and E, VWC (cm³ cm⁻³) was calculated for each pot by converting the difference between moist and oven-dry sand mass to water volume and dividing by the total volume of sand in that pot.

**Figure 9.**
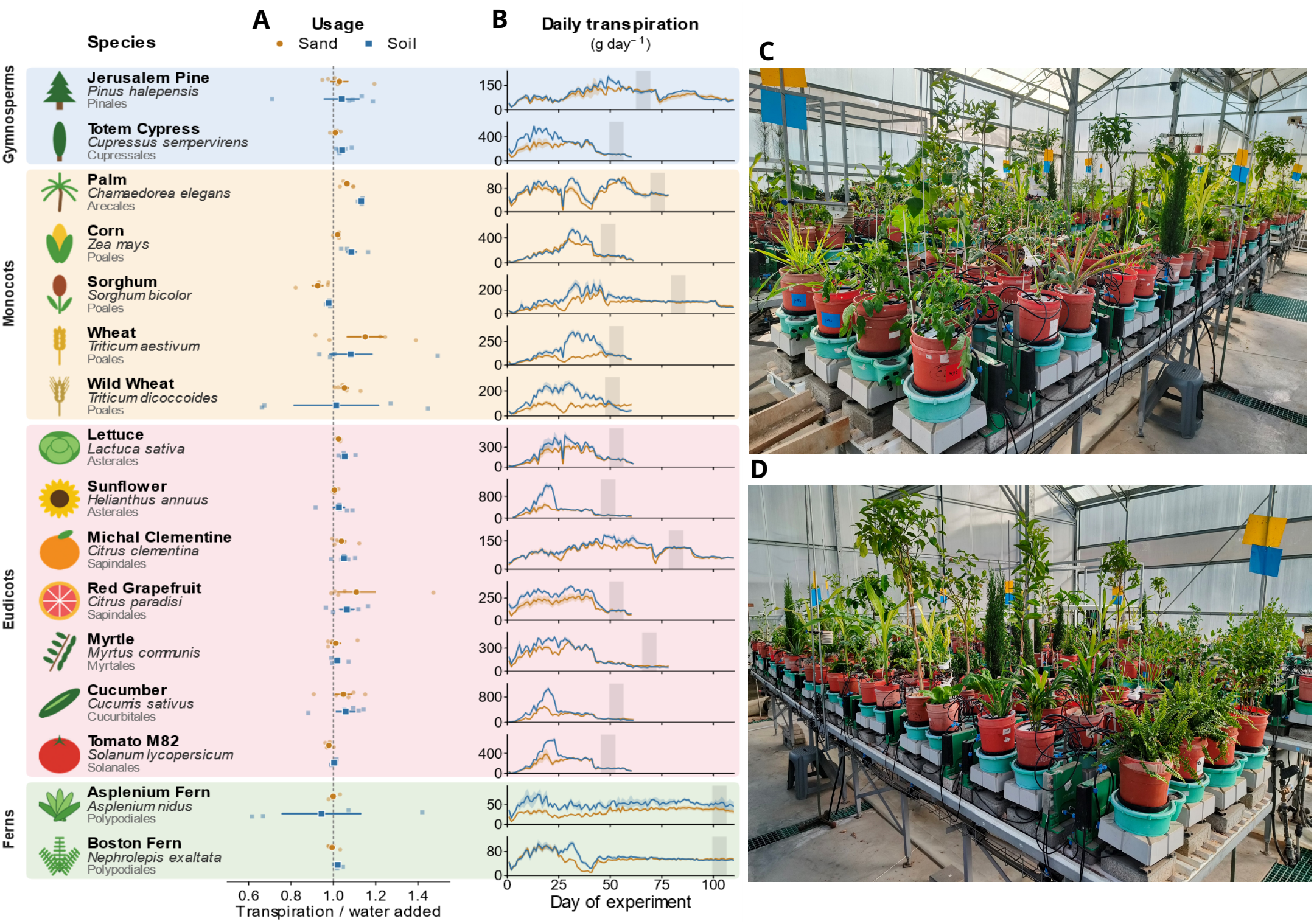
Daily use of supplied water across 16 plant types grown in sand and in potting soil. Plants were grown in 4-L pots on the PlantArray gravimetric lysimeter system during a spring–summer multi-species survey. They were first maintained under non-limiting irrigation, then transferred to fixed nightly irrigation amounts that were reduced stepwise (nominally 300, 100 and 50 mL night⁻¹, according to the transpiration capacity of each plant type), and finally rewatered. (A) Usage, the ratio between the transpiration accumulated over a 7-d window within a stable fixed-irrigation phase (nominally 100 mL night⁻¹ for most plant types and 50 mL night⁻¹ for palm, myrtle, Asplenium fern and Boston fern) and the water added to the pot over the same seven nights. The water added each night was calculated as the morning reference weight of that day minus the evening reference weight of the previous day, measured on the same load cell as transpiration. Small symbols represent individual pots and large symbols show the mean ± SE (n = 4–5 pots per plant type and substrate). Orange circles indicate sand and blue squares indicate potting soil. The dashed line marks a ratio of 1, where cumulative transpiration over the seven-day window equals the total water added to the same pot over the corresponding seven nights. The 95% confidence intervals are given in Table S4. (B) Daily transpiration over the course of the experiment (mean ± SE for each substrate; colours as in (A)). The grey band marks the 7-d window used to calculate Usage in (A). Note the different y-axis scale for each plant type. (C, D) Photographs taken from opposite sides of the same PlantArray bench (one of three in the survey) illustrate the diversity of growth forms among the 16 plant types grown together.

The greenhouse experiment produced the same general outcome across substrates (Fig. S6). Mean WT transpiration exceeded its pre-deficit level in both substrates, whereas mean GCabi transpiration remained below it (Fig. S6B). Shoot biomass and water-related traits after recovery were highest in WT grown in potting soil and lowest in GCabi grown in sand (Fig. S6D). Across environments, impaired guard-cell ABA responsiveness was associated with stronger dehydration, lower biomass and water content, and weaker transpiration recovery.

We next asked how closely daily transpiration in M82 plants with intact regulation matched a fixed nightly water supply, and how much water remained in the sand at the end of the day. We therefore exposed M82 WT plants to fixed nightly irrigation ranging from 100 to 540 mL night⁻¹ after an initial unrestricted-irrigation phase (Fig. 8). Daily transpiration rapidly adjusted to the imposed supply and stabilized by approximately day 25. Across days 26–39, mean daily transpiration represented 94.5 to 99.3% of the corresponding nightly irrigation across the full input range (Fig. 8A, inset). On day 31, plants retained a similar diurnal transpiration pattern across treatments, although at different absolute rates (Fig. 8B). The rate of increase in daily transpiration over the first four days after rewatering showed little relationship with the preceding irrigation amount (R² = 0.01; Fig. 8C). In a separate M82 experiment using 150, 75 or 50 mL night⁻¹ or withholding irrigation for one or three nights, median end-of-day sand water content was below 0.5% by volume in each treatment. Across the 39 pots shown, the median was 0.0034 cm³ cm⁻³ (Fig. 8D). In an independent comparison of WT and GCabi, median end-of-day sand water content was 0.032 cm³ cm⁻³ across 53 pots. No significant genotype difference was detected within any irrigation treatment (Tukey–Kramer test, Fig. 8E).

Finally, we tested whether the relationship between transpiration and water supply extended beyond tomato. Peak daily transpiration varied 11.5-fold among plant types in sand and 16-fold in potting soil (Fig. 9B). Among the 12 plant types assessed at a nominal irrigation of 100 mL night⁻¹, sunflower and Michal clementine exhibited the highest and lowest peak daily transpiration in potting soil, respectively (1,205 and 182 g day⁻¹). During their respective seven-day measurement windows, mean daily transpiration declined to 9% and 63% of these peaks, respectively. Yet mean usage, calculated as the ratio of cumulative transpiration to water added over the same seven days, was 1.03 and 1.05, respectively (Fig. 9A,B, Table S4). Across all 16 plant types and both substrates, mean usage ranged from 0.93 to 1.15, with 29 of the 32 means falling within 10% of unity. Some 95% confidence intervals excluded one, including those for palm (1.13, 1.12–1.15) and sorghum (0.98, 0.97–0.99) in potting soil. The transpiration recovery rate varied among plant types and substrates (Table S4) and was reported descriptively because it was not normalized for plant size or pre-deficit transpiration.

## Discussion

By the end of the day, very little water remained in the sand of pots containing M82 tomato plants. Median water content was below 0.5% by volume in each treatment (Fig. 8D). In a separate experiment, M82 plants transpired 94.5–99.3% of the nightly supply across a more than fivefold range of fixed inputs, including the smallest dose (Fig. 8A). Across 16 plant types, cumulative transpiration generally matched the seven-day water input despite large differences in peak transpiration and in the extent to which transpiration declined under restricted irrigation (Fig. 9A,B). The magnitude of transpiration reduction alone may therefore be a poor indicator of water conservation for subsequent use. Together, the tomato experiments show that plants with intact stomatal regulation can restrict transpiration during drying and still leave very little water in the sand.

After the breakpoint, midday transpiration declined more steeply in M82 than in GCabi as pF increased (Fig. 3). M82 also showed less visible leaf damage and greater shoot dry mass at harvest, and recovered a larger fraction of its pre-deficit transpiration after rewatering (Figs. 6, 7 and S6). The clearest genotype difference was in the course of drying and recovery. The water content at which transpiration began to decline depended on the growing conditions.

The breakpoint marked the beginning of detectable water limitation, not complete stomatal closure or exhaustion of the root-zone water pool. Before the breakpoint, transpiration increased with plant growth, and leaf removal proportionally reduced daily water loss (Fig. S7), showing the contribution of canopy size to maximal flux when water was readily available. During drying, Tr_midday_ departed from this increasing trajectory and began to decline. Plants then operated below the water-use rate supported under non-limiting conditions, yet continued to extract water that remained hydraulically connected to the roots. The onset of transpiration decline should therefore not be interpreted as the end of root-zone water use.

We use accessible root-zone water as an operational term for water within the rooted pot that can be extracted over the following daytime period under the prevailing substrate, atmospheric, and plant hydraulic conditions. This operational definition is distinct from the classical soil-science concept of plant-available water, commonly defined by the water-content range between field capacity and permanent wilting point. In the post-breakpoint tomato analysis, we compared daily transpiration with previous-night irrigation. In the multi-species survey, usage was the ratio of cumulative transpiration to water added over the same seven-day window. Usage-based water extraction describes the biological pattern revealed by these measurements: transpiration closely tracked irrigation, including during severe drying, and separate sand measurements showed little residual water at the end of the day. A near-proportional irrigation–transpiration relationship is compatible with a stabilized pot water balance; the notable result was not proportionality alone, but its occurrence across a wide range of fixed inputs, its persistence during severe drying, and its agreement with direct end-of-day residual-water measurements. Values slightly above one suggest that previously stored substrate water or internal plant water also contributed. Short-term release of internal plant water, often termed hydraulic capacitance, may temporarily buffer the transpiration stream during advanced dehydration (Scholz et al., 2011; Luo et al., 2021).

Accessible water is not a static substrate property. Water that is connected to roots on one day may later redistribute into less accessible pores, drain beyond the active root zone, evaporate, or be captured by neighboring roots. Root development and hydraulic plasticity further determine which parts of a heterogeneous rhizosphere remain connected to the plant through hydropatterning, xerobranching, changes in root hydraulic conductance, and spatial redistribution of uptake (Bao et al., 2014; Orman-Ligeza et al., 2018; Mehra et al., 2023; Voothuluru et al., 2024; Rickard et al., 2025). Split-root experiments in tomato likewise show that reduced uptake from one compartment can be compensated by increased uptake from a non-stressed compartment (Tzohar et al., 2021). Root foraging and usage-based extraction may therefore be complementary: roots determine which water remains accessible, whereas stomata regulate the rate, hydraulic risk, and physiological cost of its use. This possibility requires direct testing in spatially heterogeneous or competitive rooting environments.

Continued transpiration after the breakpoint implies that a hydraulically connected fraction of root-zone water remained extractable even as soil–root hydraulic resistance increased and the sustainable flux declined. This interpretation is consistent with evidence that water uptake shifts from bulk soil toward the root–soil interface during drying as total uptake and stomatal conductance decrease (Di Bert et al., 2026). During severe drying, daily transpiration continued to track irrigation even as the rate of water loss declined.

Genotype differences were clearest after the breakpoint. WT showed a steeper decline in Tr_midday_ than GCabi in all three conditions when decline was related to Ψs expressed on the pF scale, and in both greenhouse substrates when it was related to θ (Fig. 3; Tables S1 and S2). This pattern is consistent with guard-cell ABA responsiveness quantitatively moderating water loss as extraction became hydraulically more difficult, rather than acting as an on–off signal that terminated transpiration (Tardieu & Simonneau, 1998; Merilo et al., 2018; Bharath et al., 2021; Li et al., 2021; Kane & McAdam, 2023; Manandhar et al., 2024). Because the θ–Ψ_s_ relationship becomes strongly nonlinear during drying, similar changes in water content can correspond to increasingly large changes in extraction difficulty. Accordingly, the genotype difference in post-breakpoint slope was also detected in the growth room on the pF scale, where it was not detected on the θ scale.

Breakpoint location itself was context dependent. In the growth room, WT began to reduce transpiration at a higher soil water content than GCabi. In greenhouse sand, a breakpoint was detected in 23 of 24 WT plants and 13 of 30 GCabi plants. Among these plants, WT reached the breakpoint at lower soil water content and more negative soil water potential than GCabi. Correction for plant fresh-mass gain strengthened the evidence for this difference. Neither analysis detected a genotype difference in greenhouse potting soil (Figs. 3, 4 and S10). This variation is consistent with a role for interactions among substrate hydraulics, atmospheric demand, plant size, drying rate, and stomatal regulation (Hillel, 2003; Whalley et al., 2013; Cai et al., 2024). Tr_midday_ was selected for breakpoint identification because it directly represents the whole-plant flux that the root zone must supply. GS_c_ served a different purpose: after normalization for plant size and evaporative demand, it showed the more permissive conductance phenotype of GCabi. The agreement of these complementary measures indicates that the genotype contrast was not simply a consequence of differences in plant size.

Carminati et al. (2026) addressed a related but distinct stage of drought response. Their meta-analysis identified a narrow leaf vascular tension range near which stomatal downregulation begins, and their soil–plant hydraulic model attributed this convergence to diminishing gains in water extraction as soil hydraulic conductivity declines. They further proposed that evolutionary selection for a narrow range of mesophyll osmotic pressure could provide the physiological link between declining mesophyll turgor, ABA production, and stomatal closure. We did not measure leaf vascular tension, and our soil-level θ_crit_ and Ψ_s,crit_ values should not be interpreted as equivalents of their leaf-tension threshold. Rather, the present study complements that framework by examining what occurs after whole-plant transpiration has begun to decline: water use can continue under severe drying, while stomatal regulation shapes the rate of decline, plant dehydration, and recovery.

The soil-water-conservation hypothesis predicted that WT would begin to reduce transpiration in wetter soil than GCabi and leave more water in the substrate. The first prediction was supported in the growth room. In greenhouse sand, the growth-corrected analysis showed the opposite pattern among plants with a detectable breakpoint. In greenhouse potting soil, no genotype difference in breakpoint location was detected (Figs. 3 and S10). The genotype comparison likewise provided no evidence that WT left more water in the sand than GCabi under the same irrigation treatment (Fig. 8E). The measurements were more dispersed in GCabi in some treatments. Even after some leaves had died, surviving leaves on GCabi plants (Fig. 6) could have sustained transpiration and continued water uptake from the sand. Differences among plants in how much living leaf area remained may therefore explain some of the variation in end-of-day sand water content within GCabi treatments (Fig. 8E). Stomatal restriction therefore helped preserve the capacity to resume transpiration after rewatering while allowing continued use of the available water supply. Overall, the results provide stronger support for the controlled-water-exploitation hypothesis than for the soil-water-conservation hypothesis. Several limitations define the scope of this conclusion. First, late-stage soil water potential was inferred from lysimeter-derived CVWC and substrate-specific retention curves. This choice was not a substitute for absent direct measurements: in situ water-content and matric-potential sensors were included and are compared with the lysimeter estimates in Fig. S9. The direct sensors captured the general drying trends but were less consistent across the full trajectory because they sampled local positions and were affected by sensor type and generation, calibration, installation, hydraulic contact, and substrate heterogeneity. The lysimeter-based approach was therefore selected as the primary continuous, plant-specific measure for breakpoint analysis. At the dry end of the retention curve, extrapolation amplified the effect of any tissue water loss on the inferred soil water potential (Fig. 5B). In addition, CVWC was calculated with a constant tare, so plant fresh-weight gain after setup was counted as substrate water; this raised late-drought CVWC by approximately 0.05 cm^3^ cm^−3^ in the largest WT plants in the growth room, and absolute CVWC values also depend on the mean dry-substrate weight entered at setup. Median end-of-day water contents measured directly in the two sand experiments (Fig. 8D,E) were lower than the median lysimeter-derived minima in greenhouse sand, approximately 0.10 cm^3^ cm^−3^ in WT and 0.09 cm^3^ cm^−3^ in GCabi (Fig. 4B). The experiments differed in irrigation regime and sampling, so the difference cannot be attributed to the measurement method alone. Both direct medians also fell below the fitted residual water content of the sand retention curve (θr = 0.037 cm^3^ cm^−3^, Table S3). The measurements therefore show how little water could remain in the sand, even at water contents for which the fitted curve cannot provide a matric potential. Correcting CVWC for plant fresh-mass gain did not change the conclusions about genotype differences in post-breakpoint slopes. In greenhouse sand, the corrected analysis showed that WT reached the breakpoint at lower θ and higher pF than GCabi (Fig. S10). Second, the experiments used potting soil and coarse sand in restricted rooting volumes and did not include clay-rich or structured field soils. Third, Fig. 8E compares residual sand water content between genotypes at a single sampling time. How much of the remaining water each genotype could subsequently extract was not measured. In a separate experiment with M82, little water remained in the sand after either one or three consecutive nights without irrigation (Fig. 8D).

Together, the results support a working conceptual framework in which stomatal regulation coordinates the progressive exploitation of accessible root-zone water. The transpiration breakpoint marks the transition from increasing to regulated, declining whole-plant flux during progressive drying (Fig. 10). Transpiration continued after the breakpoint, and intact stomatal regulation was associated with less dehydration and better recovery after rewatering. Near-complete daily use of the supplied water was observed in the separate fixed-irrigation experiment. The relative morning rise in transpiration persisted after the breakpoint and was only weakly related to morning pF, indicating that severe drying reduced the daily flux that could be sustained rather than abolishing morning activation. Within this framework, WT represents intact guard-cell ABA responsiveness that coordinates shoot water loss with declining supply, whereas GCabi reveals the physiological cost of insufficient stomatal restriction.

**Figure 10.**
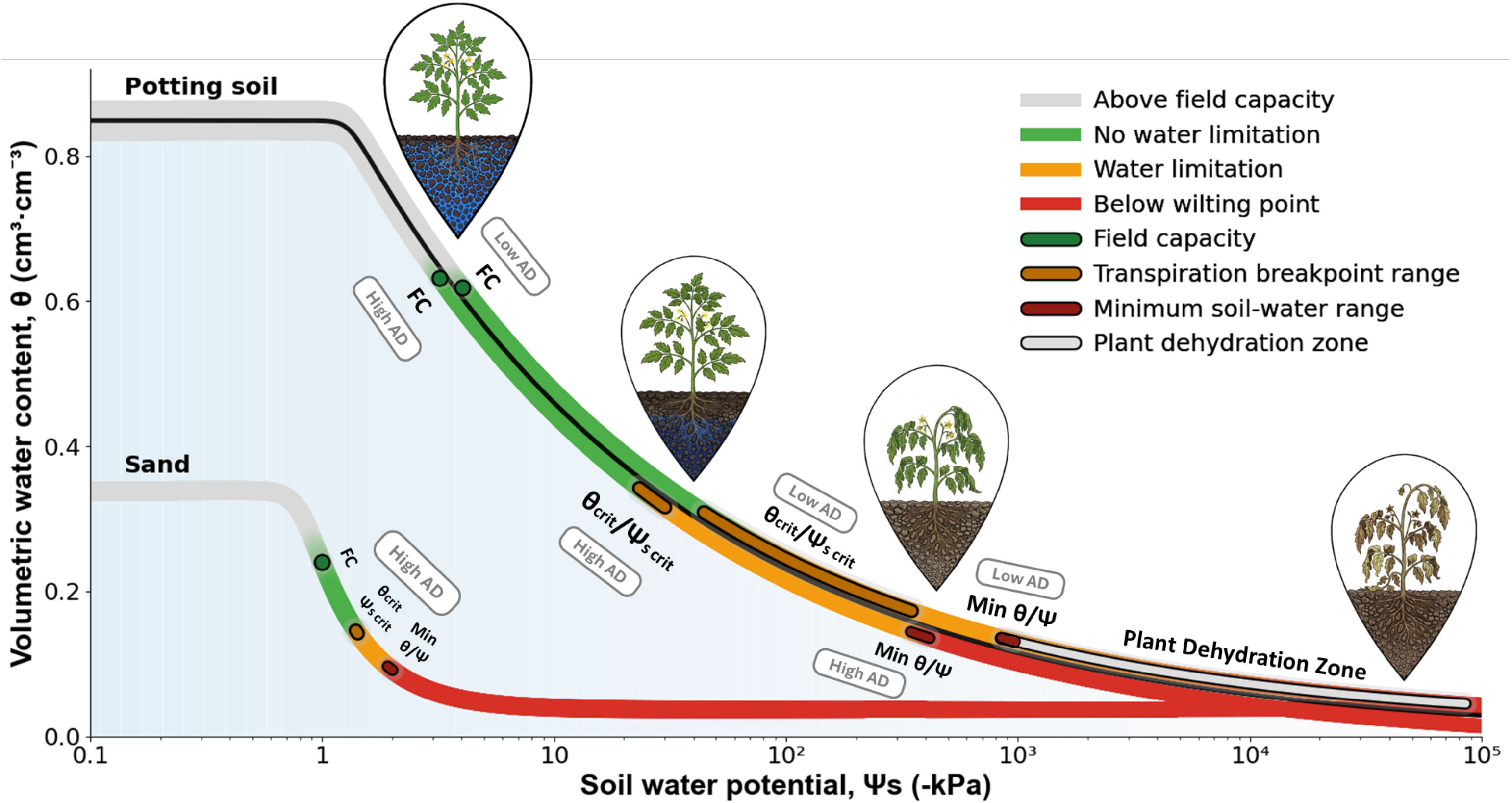
Conceptual model of stomatal regulation as controlled exploitation of accessible root-zone water. Water-retention curves relate volumetric water content (θ) to the magnitude of soil water potential (| Ψs|) in potting soil and sand. Coloured zones indicate conditions above field capacity, no water limitation, water limitation, and severe drying. Green markers indicate field capacity (FC). Orange markers indicate the range of transpiration breakpoints (θcrit and Ψs,crit). Red markers indicate the minimum soil-water states reached in the progressive-drying experiments, based on lysimeter-derived water contents and the corresponding matric potentials estimated from the substrate-specific retention curves (Fig. 4). Breakpoint positions may vary with substrate and atmospheric demand (AD). In the outlined plant-dehydration zone, stored water in plant tissues may contribute to continued water loss. The model illustrates how transpiration continues after the breakpoint as the substrate dries further, while stomatal regulation shapes the rate of transpiration decline, the extent of shoot dehydration, and recovery after rewatering.

These findings have practical implications for defining drought limitation, irrigation timing, limited-transpiration traits, and future breeding objectives. Soil water content and soil water potential remain essential descriptors, but neither provides a universal threshold for functional limitation; the transition depends on substrate hydraulics, atmospheric demand, whole-plant flux, and stomatal regulation. Similarly, reducing instantaneous transpiration may delay plant dehydration without necessarily preserving a large extractable soil-water reserve, and evidence for such conservation is strongly context dependent (Cardoso et al., 2025; Gleason et al., 2025). A future breeding objective should not focus solely on reducing water expenditure or preserving soil water as an unused reserve. Genotypes that combine high water-use and growth capacity when water is available with strong dynamic downregulation during drying may exploit the available supply more completely and productively while avoiding excessive dehydration and preserving recovery. Integrating soil hydraulic characterization with continuous whole-plant transpiration can identify when the root zone no longer sustains potential water use and distinguish water preservation from controlled exploitation. Under the controlled conditions tested here, plants continued to use accessible root-zone water during severe drying, while intact guard-cell ABA responsiveness limited dehydration and preserved the capacity to resume transpiration after rewatering.

## Acknowledgements

The authors thank Dor Batat, Nir Averbuch, and Eyal Erez for technical assistance.

## Author contributions

Conceptualization: B.H. and M.M. Methodology: B.H., A.H., A.Y., E.V., and M.M. Investigation: B.H., A.H., A.Y., O.B., E.V., and M.M. Formal analysis: B.H., A.H., and M.M. Data curation: B.H., A.H., and M.M. Project administration: M.M. Supervision: M.M. Funding acquisition: M.M. Writing —original draft: B.H., A.H., and M.M. Writing—review and editing: B.H., A.H., A.Y., and M.M.

## Data availability

The data supporting the findings of this study are presented in the main article (Figs 1–10) and the accompanying Supporting Information (Methods S1, Figs S1–S10 and Tables S1–S4).

## Supporting Information

**Methods S1.** Detailed materials and methods.

**Fig. S1.** Molecular characterisation and reduced stomatal responsiveness to abscisic acid (ABA) in three guard-cell-specific *abi1-1* (GCabi) tomato lines.

**Fig. S2.** Functional phenotyping systems used in the greenhouse and growth-room experiments.

**Fig. S3.** Soil water-retention curves for potting soil and sand.

**Fig. S4.** Temporal coordination between transpiration dynamics, daily transpiration, soil water potential and post-threshold water use during progressive irrigation deficit in the greenhouse experiment.

**Fig. S5.** Stomatal aperture responses to drought across genotypes and substrates in the greenhouse experiment.

**Fig. S6.** Recovery of transpiration and shoot water-related traits following rewatering in the greenhouse experiment.

**Fig. S7.** Proportional reduction in whole-plant daily transpiration following leaf removal under optimal irrigation.

**Fig. S8.** Environmental conditions during the multi-species fixed-irrigation survey.

**Fig. S9.** Cross-validation of in situ soil-sensor measurements against lysimeter-derived CVWC.

**Fig. S10.** Soil-water thresholds and post-breakpoint transpiration decline after correcting CVWC for plant fresh-mass gain.

**Table S1.** Plant-level piecewise-regression parameters for the growth-room experiment.

**Table S2.** Plant-level piecewise-regression parameters for the greenhouse experiment.

**Table S3.** Van Genuchten model parameters for coarse sand and potting soil.

**Table S4.** Ratio of cumulative transpiration to water added (Usage) and transpiration recovery rate, by plant group and substrate.

