## Supporting Information for "Reducing to keep using: plants can restrict transpiration and still nearly deplete root-zone water reserves"

### Methods S1. Detailed materials and methods

#### Plant Material and Experimental Setup

The tomato cultivar M82 (*Solanum lycopersicum*) was used as the wild-type (WT) reference genotype and as the genetic background for all transgenic lines generated in this study.

#### Generation of guard-cell-specific abi1-1 (GCabi; abscisic acid-insensitive) lines

The *abi1-1* allele encodes a dominant-negative protein phosphatase 2C (PP2C) variant of ABI1, a central negative regulator of abscisic acid (ABA) signaling (Gosti et al., 1999). Guard-cell-specific expression of *abi1-1* impairs ABA-induced stomatal closure. Transgenic tomato plants (*Solanum lycopersicum* cv. M82) expressing either green fluorescent protein (GFP) or *abi1-1* specifically in guard cells (GCGFP and GCabi lines, respectively) were generated using the KST1 guard-cell promoter (Kelly et al., 2017). Binary KST1:GFP and KST1:abi1-1 constructs were generated by Gateway LR recombination as described by Yaaran et al. (2019), introduced into *Agrobacterium tumefaciens* strain GV3101 by electroporation, and transferred into M82 (*sp/sp*) cotyledons using the transformation and regeneration procedures described by McCormick (1991). A companion GCGFP control line was generated in parallel in the same M82 background and used to verify promoter specificity in our transformation system. In this GCGFP line, GFP expression was confined to guard cells, as reported previously for these tomato lines by Kelly et al. (2017); these validation images are therefore not reproduced here. Thus, the GCGFP line served as a construct control confirming guard-cell-specific expression of the KST1-driven transgene in the same genetic background used for GCabi.

Putative $T_0$ regenerants were screened, and transgenic lines were identified by polymerase chain reaction (PCR) using abi1_483F (5′-TGGTCGGTTTGATCCTCAAT-3′) and 35S_terR primers (5′-GCAGGTCACTGGATTTTGGT-3′). Three independent lines (GCabi20, GCabi10, and GCabi16) were selected and self-pollinated to generate homozygous transgenic lines. For quantitative analysis of *abi1-1* expression, $T_3$ leaves were harvested and immediately frozen in liquid nitrogen. Total RNA was extracted using the Total RNA Mini Kit (Geneaid Biotech), and cDNA was synthesized using the qPCRBIO cDNA synthesis kit (PCR Biosystems) according to the manufacturers’ instructions. Reverse-transcription quantitative PCR (RT-qPCR) was performed in the presence of SYBR Green ROX Mix (Thermo Fisher Scientific) using a Corbett Research Rotor-Gene 6000 cycler. Expression of *abi1-1* was quantified using RT_abi1-1_F (5′-CCTTTCAGGCCATTCTCCGA-3′) and RT_abi1-1_R (5′-TGACCCAGAAACAGAGCATGA-3′), and normalized to TUBULIN using RT_TUB_F (5′-CACATTGGTCAGGCCGGTAT-3′) and RT_TUB_R (5′-ATCTGGCCATCAGGCTGAAT-3′). Two technical replicates were performed for each sample. Relative expression was calculated using the ΔΔCt method after normalization to TUBULIN and is presented relative to the WT M82 control, which was set to 1 (Fig. S1B). Because expression of the *abi1-1* transgene was targeted to guard cells and introduced into the M82 background, GCabi plants differed from WT primarily in guard-cell ABA responsiveness. This design provided a controlled system in which stomatal regulation was specifically impaired while minimizing broader genetic differences at the whole-plant level**.**

Reduced ABA responsiveness of GCabi stomata was confirmed by both microscopy-based stomatal aperture assays of epidermal peels and leaf-level stomatal conductance measurements (Fig. 1).

Stomatal aperture measurements were performed as described by Yaaran et al. (2019). Briefly, four WT plants and four GCabi plants were analyzed. From each plant, one leaf was sampled, and paired epidermal peels were prepared from the same leaf and assigned to either ABA or solvent-control treatment. Peels were first incubated in stomatal opening solution containing 50 mM KCl, 0.01 mM $CaCl_2$, and 10 mM MES, adjusted to pH 6.15 with KOH, under a light intensity of approximately 150 µmol $m^{-2}$ $s^{-1}$ for 1.5 h, as described by Acharya et al. (2013). The peels were then transferred for 1 h to the same solution supplemented with 10 µM ABA ((+)-cis, trans-abscisic acid; Biosynth, Staad, Switzerland) or to the corresponding solvent-control solution containing 0.1% ethanol. Stomata were imaged using a bright-field inverted microscope (1M7100; Zeiss, Jena, Germany) equipped with a Hitachi HV-D30 charge-coupled device (CCD) camera (Hitachi, Tokyo, Japan). Stomatal aperture was quantified using ImageJ software, with calibration performed using a microscopic ruler (Olympus, Tokyo, Japan).

Leaf-level stomatal conductance responses of M82 and GCabi16 to ABA (Fig. 1C) were assessed using an LI-600 porometer (LI-COR Inc., Lincoln, NE, USA). Leaves were sprayed with 50 µM ABA supplemented with 0.5% (v/v) mineral oil EOS as a surfactant, at a volume sufficient to uniformly cover the leaf surface. Control leaves were sprayed with the corresponding solution without ABA. Stomatal conductance was measured 2 h after spraying, at 11:00 ± 6 min. Four biological replicates were analyzed per genotype × treatment. The six technical measurements per plant were averaged before testing the effect of ABA within each genotype.

In a separate comparison of M82, GCabi20, GCabi10 and GCabi16 (Fig. S1C), leaf stomatal conductance was measured after control or 50 µM ABA treatment at a photosynthetic photon flux density of approximately 900–1,000 µmol $m^{-2}$ $s^{-1}$. Each measurement was made on a different plant. Each genotype had two control plants and three ABA-treated plants, except GCabi10, which had two ABA-treated plants. Percentage reduction was calculated relative to the mean control conductance of each genotype. Two-sided Welch–Satterthwaite contrasts compared each line with M82 for conductance after ABA treatment and for the ABA-induced decrease in conductance. P values were Holm-adjusted across the six comparisons. A two-way ANOVA tested the genotype × ABA interaction, with a joint contrast for differences in ABA response among the three GCabi lines.

For the 2018 irrigated greenhouse trial (Fig. S1D), shoot dry mass was measured at harvest in M82 and T1 progeny of the three GCabi lines. Harvest dates varied within the season. Each line was compared with M82 within the same season using a two-sided Welch’s t-test. P values were Holm-adjusted across all eight within-season line–M82 comparisons in the three-year dataset.

#### Late-drought stomatal aperture measurements, Fig. S5

Stomatal aperture under greenhouse control and drought conditions was quantified near the end of the irrigation-deficit period using abaxial leaf epidermal imprints collected on 21 April 2024 (Fig. S5). Imprints were prepared using light-bodied vinyl polysiloxane dental resin applied to the leaf surface and removed after drying, following the detailed imprinting protocol described by Gosa et al. (2026). Mirror images of the resin imprints were prepared using nail polish, mounted on microscope slides, imaged by bright-field microscopy, and analyzed using ImageJ. Measurements were performed on WT and GCabi plants grown in potting soil or sand, as shown in Fig. S5.

#### Continuous soil–plant–atmosphere measurements and derived variables (Fig. 2 and Figs. S2 and S9)

Comparative measurements were performed using the PlantArray load-cell lysimeter platform (Plant-DiTech, Yavne, Israel), which enables continuous gravimetric monitoring of pot weight at 3-min intervals together with automated, pot-specific irrigation control and parallel acquisition of environmental variables. The platform was used in both the semi-controlled greenhouse and the controlled growth room (Fig. S2). A technical description of the gravimetric principles of the system was provided previously (Halperin et al., 2017; Dalal et al., 2020); below we describe the variables derived and used in the present study.

#### Transpiration rate and daily transpiration

**Instantaneous transpiration rate (Tr, g $min^{-1}$)** was calculated from the decrease in pot weight between consecutive 3-min measurements (Eq. 1).

**Eq. 1:**

$$Tr_i = \frac{W_{i-1} - W_i}{\Delta t}$$

where Wi-1 and Wi are consecutive pot weights (g), Δt is the measurement interval (3 min), and Tri is expressed in g $min^{-1}$.

**Midday transpiration rate ($Tr_{midday}$)** was calculated as the mean of 20 consecutive 3-min measurements collected between 13:00 and 13:57.

**Daily transpiration (dt, g $d^{-1}$)** was calculated as cumulative daytime water loss (Eq. 2).

**Eq. 2:**

$$dt_d = W_{predawn,d} - W_{aftersunset,d}$$

where $W_{predawn, d}$ is system weight before the onset of daytime transpiration on day (d), and $W_{aftersunset, d}$ is the corresponding weight after sunset. Because soil surface evaporation was minimized by the pot cover and drip-tray configuration of the lysimeter units, daytime weight loss primarily reflected plant transpiration.

#### Environmental variables

Vapor pressure deficit (VPD, kPa) was calculated from air temperature and relative humidity measured by the meteorological stations associated with each facility. Photosynthetic photon flux density (PPFD, µmol $m^{-2}$ $s^{-1}$) was recorded continuously by the environmental monitoring units. Ambient barometric pressure ($P_{atm}$, kPa) was recorded and used for the calculation of canopy stomatal conductance.

#### Canopy stomatal conductance

**Canopy stomatal conductance (GSc, g water $min^{-1}$ g $plant^{-1}$) was calculated as a whole-plant conductance index by normalizing transpiration rate to plant fresh mass and atmospheric evaporative demand (Eq. 3).**

**Eq. 3:**

$$GSc_d = \frac{Tr_{midday,d} \times P_{atm,d}}{CPW_d \times VPD_{midday,d}}$$

where $Tr_{midday, d}$ is midday transpiration rate on day (d), $P_{atm,d}$ is ambient barometric pressure, $CPW_d$ is calculated plant fresh weight on day (d), and $VPD_{midday, d}$ is mean midday vapor pressure deficit. Thus, GSc expresses transpiration per unit plant mass under the prevailing evaporative demand and was used here as a canopy-scale proxy for stomatal conductance.

#### Calculated volumetric water content

The calculated volumetric water content (CVWC, $cm^3$ $cm^{-3}$) values reported by SPAC Analytics followed the relationship CVWC = (Wt − Wtare)/(ρw × Vsub), where Wt is the total system mass, Wtare is the constant tare set at experiment setup, ρw is the assumed water density (1 g $cm^{-3}$), and Vsub is the substrate volume entered into the software (3,500 $cm^3$ in both the greenhouse and the growth room). For each plant, regression of CVWC against Wt using observations below the well-watered ceiling gave $R^2 = 1.000$. During the well-watered phase, CVWC was capped at the pot-capacity value. Because the tare was fixed at setup, subsequent gains in plant fresh mass were counted as substrate water in the original CVWC estimates. By the end of drought, this overestimation reached approximately 0.05 $cm^3$ $cm^{-3}$ in the largest WT plants in the growth room. The primary lysimeter-based analyses used the original CVWC values and the pF estimates derived from them. In a separate sensitivity analysis for Fig. 3, we used calculated plant fresh weight (CPW) to estimate the gain in plant fresh mass after setup. We subtracted this gain from the recorded system mass, recalculated CVWC and pF, and refitted the breakpoint models. Correcting for plant fresh-mass gain did not change the conclusions about genotype differences in post-breakpoint slopes (Fig. S10). In greenhouse sand, WT reached the breakpoint at lower $\theta$ ($P = 0.007$) and higher pF ($P = 0.009$) than GCabi after correction. In the growth room, WT reached the breakpoint at lower pF than GCabi ($P = 0.022$). Excluding seven observations from three plants for which corrected CVWC approached zero and inferred pF exceeded 7.3 gave $P = 0.004$ for this comparison. Three greenhouse plants with tare values more than 3 robust standard deviations from the substrate median were excluded (see Breakpoint analysis). Lysimeter-derived CVWC provided a continuous estimate of substrate water status for each plant. During severe dehydration, changes in plant tissue water content could also affect the estimates. The lysimeter covers minimised soil surface evaporation, so daytime mass loss primarily reflected transpiration. We refer to soil matric potentials inferred from CVWC late in drought as lysimeter-derived estimates.

#### Independent soil sensor measurements

Substrate water status was also monitored using commercial soil sensors integrated into the PlantArray system. Volumetric water content was monitored using 5TE and TEROS 12 sensors, and soil matric potential was monitored using TEROS 21 and TEROS 32 sensors (METER Group, Pullman, WA, USA). Raw sensor and lysimeter data were transmitted to the SPAC Analytics platform and processed using sensor-specific calibration equations. Sensor measurements generally followed the expected drying trends and broadly agreed with the substrate-specific HYPROP water-retention curves (Fig. S9). However, because in situ soil sensors are sensitive to sensor type, probe generation, soil-specific calibration, local substrate heterogeneity, installation conditions, and hydraulic contact with the surrounding substrate, these measurements were used for independent verification of drying trends rather than as the primary input for breakpoint analyses.

In a subset of experiments, two generations of TEROS 21 sensors were used, Gen 1 (v406) and Gen 2 (v601). According to technical correspondence with METER Group, the Gen 1 TEROS 21 cannot resolve the range between 0 and −10 kPa, whereas Gen 2 includes a measurement range extending closer to saturation. Consistent with this, Gen 1 sensors frequently reported values near −10 kPa even under well-watered conditions, whereas Gen 2 sensors reported values closer to the expected range near field capacity. Therefore, TEROS 21 measurements near saturation were interpreted qualitatively, especially for Gen 1 sensors, and were not used as the primary basis for estimating threshold positions or trajectories late in drought.

The main analyses were therefore based on lysimeter-derived CVWC, which provided continuous, plant-specific gravimetric estimates of water depletion. The sensor measurements independently confirmed the overall drying patterns in each substrate.

### Agronomic water-use efficiency

For each plant, agronomic water-use efficiency (WUE, $g\ g^{-1}$) was calculated as final dry biomass at harvest divided by cumulative transpiration over the experiment (Eq. 4).

**Eq. 4:**

$$WUE_p = \frac{DW_{final,p}}{\sum_{d=1}^{n} dt_{d,p}}$$

where $DW_{final,p}$ is final dry biomass of plant (p), and $\sum_{d=1}^{n} dt_{d,p}$ is cumulative transpiration of that plant over all experimental days. WUE therefore expresses final dry biomass per unit water transpired ($g\ g^{-1}$).

### Reconstruction of calculated plant fresh weight

To reconstruct plant fresh-weight dynamics non-destructively, we combined plant-specific WUE, daily transpiration, and genotype-specific time-dependent dry-matter fractions. Daily dry-matter production for each plant on day (d) was estimated using Eq. 5.

**Eq. 5:**

$$DWgain_{d,p} = WUE_p \times dt_{d,p}$$

where $DW_{gaind,p}$ is estimated daily dry-matter gain of plant (p) on day (d).

Because tissue dry-matter fraction changes during progressive drought, daily dry-matter gain was converted to fresh-weight gain using a time-dependent dry-matter fraction (DMF). At the beginning of the experiment, while all plants were still well watered, DMF was set to 0.20. From the onset of controlled drought ($d_0$) until harvest ($d_h$), DMF was interpolated linearly from its initial value to the genotype-specific value measured at harvest (Eq. 6).

**Eq. 6:**

$$DMF_{d,g} = 0.20 + \left(\frac{DMF_{final,g} - 0.20}{d_h - d_0}\right) \times (d - d_0)$$

where $DMF_{d,g}$ is the dry-matter fraction on day (d) for genotype (g), and $DMF_{final,g}$ is the mean final dry-matter fraction measured for that genotype at harvest. This interpolation captures the gradual increase in tissue dry-matter fraction expected during progressive dehydration.

Daily fresh-weight gain was then calculated using Eq. 7.

**Eq. 7:**

$$FWgain_{d,p} = \frac{DWgain_{d,p}}{DMF_{d,g}}$$

where $FW_{gaind,p}$ is the estimated fresh-weight increment of plant (p) on day (d).

Finally, cumulative calculated plant fresh weight (CPW, g) was reconstructed using Eq. 8.

**Eq. 8:**

$$CPW_{d,p} = CPW_{0,p} + \sum_{k=1}^{d} FWgain_{k,p}$$

where $CPW_{0,p}$ is the initial fresh weight at the start of the reconstruction period. Final reconstructed fresh weights closely matched destructively measured fresh weights at harvest. The method combines dry biomass per unit water transpired with the progressive increase in tissue dry-matter fraction expected during soil drying, thereby providing a non-destructive estimate of daily and cumulative biomass accumulation under drought.

#### Experimental facilities

Experiments were conducted in two contrasting environments at the Hebrew University of Jerusalem, Rehovot, Israel: a semi-controlled I-Core greenhouse and a controlled growth room (Fig. S2). The greenhouse experiment was conducted from March to April 2024, and the growth-room experiment from March to May 2025. Both facilities enabled simultaneous measurements of soil, plant, and atmospheric variables using the PlantArray platform. In the greenhouse experiment, plants were grown under naturally fluctuating radiation and evaporative demand. Environmental conditions were monitored using VP-4 microclimate sensors (METER Group, Pullman, WA, USA), and a WatchDog station was used to provide continuous PPFD measurements. In the growth-room experiment, plants were grown under controlled temperature and artificial lighting, and atmospheric conditions were monitored using a WatchDog meteorological unit. In both systems, gray thermal covers were placed over the lysimeter units to reduce heat load on the load cells and improve measurement stability.

#### Experimental layout

In the greenhouse experiment, genotype and substrate were crossed. WT and GCabi plants were grown in 4-L pots filled with 3.5 L of either potting soil or sand and were arranged randomly on the PlantArray lysimeter array. In the growth room, WT and GCabi plants were grown in 4-L pots containing potting soil only. Sand was not included in the growth-room experiment because spatial constraints limited the number of experimental units. Potting soil was therefore selected as the single substrate, both to maximize replication under controlled atmospheric conditions and because its higher water-holding capacity was expected to provide a broader dynamic range of soil water states, thereby improving resolution of genotype-dependent differences in transpiration decline and recovery.

The greenhouse drought treatment included 28 WT plants in potting soil, 28 WT plants in sand, 32 GCabi plants in potting soil, and 32 GCabi plants in sand; the number of plants used in each analysis is given in the figure legends and under Breakpoint analysis. The growth-room experiment included 11 WT plants and 11 GCabi plants, all grown in potting soil; one GCabi plant was excluded because of a load-cell failure, leaving 10 GCabi plants for analysis. Plants were irrigated regularly until the first individuals exceeded daily transpiration values of approximately 200 g $day^{-1}$, at which point the dehydration treatment was initiated.

#### Leaf-removal assay under optimal irrigation (Fig. S7)

To examine the relationship between transpiring leaf area and whole-plant daily transpiration under non-limiting soil-water conditions, a leaf-removal assay was conducted under optimal irrigation. One to six leaflets were removed from each of five fully expanded leaves per plant, and the fresh mass of the removed leaflets was recorded for each plant. Daily transpiration was measured before and after leaflet removal. The day-to-day change in daily transpiration of uncut control plants was used to estimate the transpiration expected for each treated plant in the absence of leaflet removal. The relationship between removed leaf mass and NDT was evaluated by linear regression. This assay was used to verify that changes in whole-plant daily transpiration scale with the amount of transpiring leaf tissue under well-watered conditions.

#### Deficit irrigation treatment, Figs. 2–7 and S4–S6

To impose gradual and standardized soil drying in the main WT-GCabi comparison experiments, irrigation was regulated using the PlantArray feedback-irrigation tool. For each plant, irrigation on day n was calculated from transpiration on the previous day according to Eq. 9:

**Eq. 9:**

$$I_n = T_{n-1} - DN$$

where $I_n$ is the irrigation volume applied on day n, $T_{n-1}$ is the transpiration measured on the previous day, and DN is the predefined dehydration number, all expressed in mL. DN therefore represents a fixed daily reduction in irrigation relative to the previous day’s transpiration. Because irrigation was recalculated individually for each plant, plants with different absolute transpiration rates received different irrigation volumes while following a similar dehydration trajectory. This feedback-based approach minimized divergence in soil drying among individuals and generated the progressive decline in CVWC and increase in pF shown in Fig. 2E,F,K,L. Within each treatment group, DN was fixed and was selected according to the plant with the lowest preceding-day transpiration. Thus, the lowest-transpiring plant received the minimum irrigation volume, which in some cases was zero, while all other plants received irrigation equal to their own preceding-day transpiration minus the same DN. This imposed a common absolute irrigation deficit while accounting for differences in plant water use. DN values ranged from 50 to 190 mL $day^{-1}$ among treatment groups.

### Fixed-irrigation experiments in tomato (Fig. 8)

To test how closely daily transpiration matched the nightly water supply, M82 WT tomato plants were grown in 4-L pots on the PlantArray gravimetric lysimeter system under non-limiting irrigation during the initial growth phase. On day 21, plants were transferred to fixed nightly irrigation treatments ranging from 100 to 540 mL $night^{-1}$. Daily transpiration was calculated from daytime gravimetric mass loss as described above. Mean daily transpiration over days 26–39 was compared with the nightly irrigation input (Fig. 8A, inset). Day 31 was used to illustrate the diurnal transpiration pattern (Fig. 8B). Recovery was quantified as the slope of daily transpiration over the first four days after rewatering (Fig. 8C). End-of-day sand water content was measured in two separate experiments. In the first, M82 plants received 150, 75 or 50 mL $night^{-1}$, or irrigation was withheld for one night (0) or three consecutive nights (0L). The respective sample sizes were 7, 8, 8, 9 and 7 pots (Fig. 8D). In the second, WT (M82) and GCabi plants received 100, 250 or 400 mL $night^{-1}$ or were maintained under well-watered conditions (53 plants in total, Fig. 8E). At the end of the daytime transpiration period, we processed each pot separately. We sieved the entire contents to remove the roots, collected all the sand in a wide aluminium tray and weighed it. We then spread the sand across the tray and dried it at 105 °C for three days, until two consecutive weighings gave the same mass. We converted the difference between moist and dry sand mass to water volume using a water density of 1 g $cm^{-3}$ and divided this water volume by the total volume of sand in that pot to obtain volumetric water content ($cm^3$ $cm^{-3}$).

### Multi-species fixed-irrigation survey (Fig. 9 and Table S4)

To test whether cumulative transpiration also matched the water supplied to other plant types, a multi-species fixed-irrigation survey was conducted during the spring and summer in Israel using the PlantArray gravimetric lysimeter platform. The experiment included 16 phylogenetically and functionally diverse plant types, representing herbaceous crops, cereals, woody species, citrus, conifers, palms, and ferns. Figure 9 shows water usage (A) and daily transpiration (B) for the 16 plant types in phylogenetic order. For each plant type and substrate, peak daily transpiration was defined as the highest daily mean across pots before the seven-day measurement window. Mean daily transpiration during this window was expressed as a percentage of the corresponding peak. Table S4 reports mean water usage and the transpiration recovery rate by plant type and substrate. Greenhouse environmental conditions during the survey are shown in Fig. S8. All plants were grown in 4-L pots in either potting soil or sand and arranged in a randomized block design. The 155 pots in this survey were distributed across three of the four benches used in the full greenhouse experiment. All 16 plant types were represented on each of these three benches. The water usage analysis included 152 of the 155 pots, with four or five pots per plant type and substrate combination (Table S4). Annual herbaceous and cereal species, including corn, cucumber, tomato, sunflower, sorghum, lettuce, and wheat, were germinated and grown before transfer to the PlantArray system at approximately three weeks of age. All other plant types were obtained from commercial nurseries as young plants grown in small nursery containers, generally below 1 L, and were transplanted into 4-L pots to allow continued root and shoot development during the experiment.

Plants were initially maintained under non-limiting irrigation to allow acclimation and development of maximal daily transpiration under the experimental conditions. Because maximal transpiration differed widely among plant types, fixed-irrigation transitions were adjusted according to transpiration capacity. Higher-transpiring plant types were generally shifted first to 300 mL $night^{-1}$, whereas lower-transpiring plant types were transferred directly to 100 mL $night^{-1}$. All plant types were then maintained at 100 mL $night^{-1}$ for several days and subsequently reduced to 50 mL $night^{-1}$ before rewatering. Based on the substrate-specific field-capacity values used in this study, 100 mL $night^{-1}$ corresponded to approximately 10% of the field-capacity water content of a 4-L sand-filled pot and approximately 4% of that of a 4-L potting-soil-filled pot.

Daily transpiration was calculated from gravimetric mass loss as described above. For each pot, we calculated water usage as cumulative transpiration over seven consecutive days divided by the total water added to that pot over the corresponding seven nights. We calculated the water added each night by subtracting the previous evening’s reference weight from the following morning’s reference weight on the same load cell. The seven-day window fell within a stable irrigation phase of nominally 100 mL $night^{-1}$ for most plant types and 50 mL $night^{-1}$ for palm, myrtle, Asplenium fern and Boston fern (Fig. 9B, grey band). We report the mean of the per-pot ratios for each plant type and substrate, with a 95% confidence interval based on the t distribution ($n - 1$ degrees of freedom, Table S4). A usage ratio of 1 indicates that cumulative transpiration equalled the total water added over that window (Fig. 9A).

Plants were rewatered after the fixed-irrigation phase. For each plant type and substrate, we averaged daily transpiration across pots and over four consecutive measurement dates during recovery. We subtracted the irrigation reference from this mean and divided the difference by the three-day interval between the first and last measurements to obtain the transpiration recovery rate (mL $d^{-2}$, Table S4). The irrigation reference was 50 mL $d^{-1}$ for Jerusalem pine, Michal clementine, palm, myrtle and Boston fern, and 100 mL $d^{-1}$ for the other plant types with recovery estimates.

The transpiration recovery rate could not be estimated for wheat and wild wheat, which had completed their life cycle before rewatering, or for Asplenium fern, which transpired little during deficit irrigation and showed no clear increase after rewatering, consistent with mild water stress. Environmental conditions during the survey were recorded continuously by the greenhouse weather station at approximately 3-min intervals, including photosynthetic photon flux density (PPFD), air temperature, relative humidity (RH), and vapor pressure deficit (VPD) (Fig. S8).

#### Soil substrates and soil water-retention curves (Figs. 4, 10 and S3 and Table S3)

To capture contrasting substrate hydraulic behavior, we selected two growth media representing markedly different positions along the soil water-retention continuum: coarse 20/30 sand (Negev Industrial Minerals Ltd., Israel) and a commercial compost-based potting substrate (Bental 11, Tuff Merom Golan, Israel). The coarse sand provided a rapidly draining, low water-holding mineral substrate with a narrow range of plant-available water, whereas the potting substrate exhibited substantially greater water retention and a broader range of extractable water. These contrasting hydraulic properties enabled evaluation of genotype-dependent transpiration responses under distinct substrate contexts. Additional characterization of both media was described previously (Dalal et al., 2020).

Soil water-retention curves were determined using the HYPROP 2 soil moisture release curve system (METER Group, Pullman, WA, USA). Four independent replicates were analyzed for each substrate under controlled laboratory conditions at 25 °C. The HYPROP system combines gravimetric measurements of water content with continuous matric potential measurements from two embedded tensiometers, thereby allowing reconstruction of the soil water retention relationship over the drying range examined here (Fig. S3A,B).

Retention data were fitted using the van Genuchten model (van Genuchten, 1980; Eq. 10):

**Eq. 10:**

$$\theta(h) = \theta_r + \frac{\theta_s - \theta_r}{\left[1 + (\alpha h)^n\right]^m}$$

where $\theta(h)$ is volumetric water content at the magnitude of the pressure head h (cm $H_2O$), $\theta_r$ and θs are the residual and saturated volumetric water contents ($cm^3$ $cm^{-3}$), $\alpha$ ($cm^{-1}$) is a shape parameter related to the inverse of the air-entry value, n describes pore-size distribution, and m determines curve steepness. Conversion between pressure head and pressure units followed the relationship 1 cm $H_2O$ = 0.0980665 kPa. Because our analyses required estimation of soil matric potential from gravimetrically derived volumetric water content, we applied the inverse form of the van Genuchten relationship to express pressure head as a function of $\theta$. Fitted parameter estimates for each substrate are provided in Table S3, and the resulting retention curves are shown in Fig. S3B. Thresholds estimated from the separate CVWC and pF regressions were projected independently onto the fitted retention curves to place whole-plant transpiration thresholds within the hydraulic context of each substrate (Fig. 4). Minimum soil-water states were defined for each plant as the lowest CVWC reached during the dehydration treatment, and the corresponding soil matric potential was estimated from the fitted substrate-specific water-retention curve.

**Table S3: Van Genuchten model parameters for coarse sand and potting soil**

| Parameter | Coarse sand | Potting soil |
| --- | --- | --- |
| $\alpha$ | 0.1196 | 0.0757 |
| n | 10.738 | 15 |
| $\theta_r$ | 0.037 | 0 |
| $\theta_s$ | 0.339 | 0.849 |
| m | 0.178 | 0.02 |

To facilitate comparison across substrates and experiments, soil matric potential was also expressed on the logarithmic pF scale, defined in Eq. 11.

**Eq. 11:**

$$pF = \log_{10} |h|$$

where h is the absolute pressure head in cm $H_2O$. Higher pF values therefore correspond to drier substrate conditions.

### Breakpoint analysis

Breakpoint analysis was performed to identify the transition from increasing or maximal midday transpiration to declining transpiration during progressive irrigation deficit. For each plant, $Tr_{midday}$ was analyzed separately as a function of calculated volumetric water content (CVWC) and as a function of soil water potential expressed as pF, using observations collected from the onset of the dehydration treatment onward. A two-segment piecewise linear regression was fitted separately for each plant and soil-water variable using the pwlf Python package. The fitted change point defined the transpiration breakpoint. Its x-coordinate was defined as $\theta_{crit}$ for CVWC-based fits or $\Psi_{s,crit}$ for pF-based fits, and its y-coordinate was defined as $Tr_{midday}$ at the breakpoint. Pre-breakpoint and post-breakpoint slopes, $\theta_{crit}$ or $\Psi_{s,crit}$, and $Tr_{midday}$ at the breakpoint were extracted for each plant. Because pwlf orders segments by x-value, the two segments were labelled pre- and post-breakpoint according to their order in time (the post-breakpoint segment is the low-CVWC or high-pF segment), and a fixed random seed was used (breakpoint estimates varied by $< 10^{-4}$ across seeds). The same inclusion rule was applied to all plants. Plants were excluded as technical failures when CVWC did not change (fewer than four distinct daily values or a range $< 0.02$ $cm^3$ $cm^{-3}$), when midday Tr was below $-0.05$ g $min^{-1}$, when the tare was an outlier, or when a single-day $Tr_{midday}$ value exceeded three times the plant's median. Plants were classified as having no breakpoint within the measurement window when either fitted segment contained fewer than three daily points or $Tr_{midday}$ did not decline after the change point; these plants were included when comparing the frequency of breakpoint detection and excluded from comparisons of fitted breakpoint parameters. In the greenhouse, technical exclusions were 3 WT plants in potting soil (tare), 4 WT plants in sand and 2 GCabi plants in sand; no breakpoint within the window was found for 1 of 32 GCabi plants in potting soil, 17 of 30 GCabi plants in sand and 1 of 24 WT plants in sand (Fisher's exact test for sand, $P < 0.001$). The resulting sample sizes were WT potting soil, $n = 25$; GCabi potting soil, $n = 31$; WT sand, $n = 23$; and GCabi sand, $n = 13$. In the growth room, all 21 plants met the criteria. Genotype comparisons were performed within each environment and substrate using plant-level fitted parameters as the units of replication. Confidence intervals for genotype mean $\theta_{crit}$ and $\Psi_{s,crit}$ values were calculated in Python and are shown in Fig. 3 as shaded vertical bands.

#### Post-breakpoint irrigation and morning-transpiration analyses

For the post-breakpoint temporal analyses shown in Fig. 5A,B and Fig. S4, transpiration rate, daily transpiration, and soil matric potential were plotted during the deficit phase after the transpiration breakpoint had been crossed. Transpiration rate was shown for daytime hours only, between 06:00 and 20:00, whereas daily transpiration was calculated as total daytime water loss per plant per day. Soil matric potential was estimated from CVWC using the fitted substrate-specific water-retention curves. For two of the ten GCabi plants in Fig. 3, lysimeter-derived CVWC fell to 0.012–0.013 $cm^3$ $cm^{-3}$, corresponding to an extrapolated pF of approximately 7.2, beyond the measured range of the retention curve. These two plants were excluded from the post-breakpoint time series, leaving 11 WT and 8 GCabi plants in Fig. 5A,B. For the growth-room post-threshold analysis shown in Fig. 5C, previous-night irrigation was defined as the total irrigation volume supplied to each plant during the night preceding the daily transpiration measurement. The relationship between previous-night irrigation and daily transpiration was evaluated separately for WT and GCabi using linear regression. The transpiration-to-irrigation ratio was calculated for each plant-day as daily transpiration divided by previous-night irrigation. For Fig. 5D, morning transpiration acceleration was calculated for each plant-day between 08:00 and 10:30 as the change in transpiration rate over time. This value was normalized by the maximum transpiration rate reached by the same plant within that morning interval. The normalized morning acceleration was then related to soil water potential at 07:00, expressed as pF, using linear regression.

#### Recovery after rewatering, Fig. 7 and Fig. S6

Recovery was assessed after plants had reached a steady low-transpiration phase during the progressive deficit-irrigation experiment. In the growth-room experiment (Fig. 7), plants were then maintained under an extended severe-drought phase for either 3 or 7 additional days before rewatering. Mean recovery was calculated separately for each drought-duration treatment as the percentage of daily transpiration restored relative to the corresponding pre-deficit maximal daily transpiration level, using the recovery reached within one week after rewatering. Although daily transpiration trajectories are shown beyond this period for some plants in Fig. 7A, the recovery values used for comparison were calculated over the one-week recovery window.

Shoot fresh weight and dry weight in the growth-room experiment were measured destructively at the end of the steady low-transpiration phase, before rewatering, using a separate subset of four plants per genotype (Fig. 7D). Shoot water content was calculated as fresh weight minus dry weight.

In the greenhouse experiment (Fig. S6), recovery was assessed over a shorter 4-day period after rewatering, with recovery initiated at the same time for all genotype × substrate groups. In this experiment, shoot fresh weight, dry weight, and shoot water content were measured after the recovery period on the same plants used for the recovery analysis. Therefore, greenhouse shoot traits represent the combined outcome of drought injury and recovery capacity.

### Statistical analysis and data visualization

Statistical analyses were performed using JMP Pro 19 (SAS Institute Inc., Cary, NC, USA) and Python. Prior to hypothesis testing, homogeneity of variances was assessed using Levene’s test. When variances differed significantly, Welch’s t-test was applied; otherwise, Student’s t-test with pooled variance was used. All t-tests were two-sided. Statistical significance was assessed at $\alpha = 0.05$. For multiple group comparisons, one-way analysis of variance (ANOVA) followed by Tukey–Kramer honestly significant difference (HSD) post hoc comparisons was used. Regression analyses, including coefficient of determination ($R^2$) calculations, were performed in Python using scikit-learn. Piecewise linear regression was implemented using the pwlf library. Confidence intervals for regression parameters were computed in Python. Additional data handling and statistical calculations were performed using pandas, NumPy, and SciPy. Data visualization was performed using Matplotlib and seaborn.

**A**

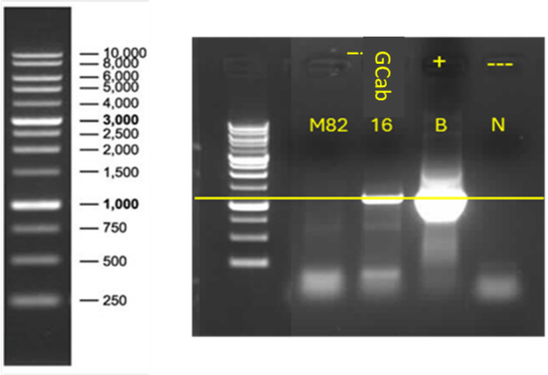

**B**

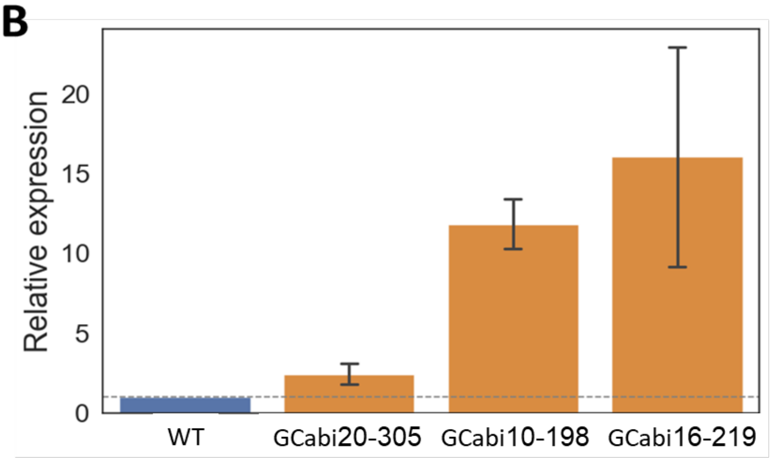

**C**

| | Stomatal conductance (mol $H_2O$ $m^{-2}$ $s^{-1}$) | | | Adjusted P vs WT M82 | |
| --- | --- | --- | --- | --- | --- |
| Genotype | Control | 50 µM ABA | Reduction (%) | Conductance after ABA | ABA response |
| WT M82 | 0.403 ± 0.012 | 0.105 ± 0.028 | 73.9 | Reference | Reference |
| GCabi20 | 0.462 ± 0.007 | 0.406 ± 0.050 | 12.0 | 0.036 | 0.039 |
| GCabi10 | 0.385 ± 0.044 | 0.373 ± 0.018 | 3.0 | 0.020 | 0.039 |
| GCabi16 | 0.512 ± 0.002 | 0.433 ± 0.010 | 15.5 | 0.020 | 0.021 |

**D**

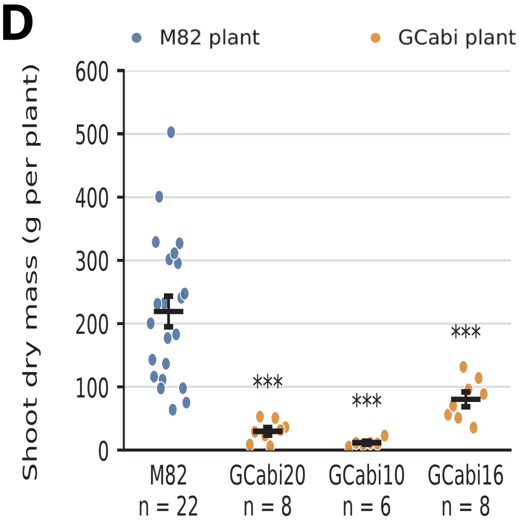

**Supplementary Figure 1. Molecular characterisation and reduced stomatal responsiveness to abscisic acid (ABA) in three guard-cell-specific *abi1-1* (GCabi) tomato lines.** (A) PCR detection of the *abi1-1* transgene in GCabi16 using primers abi1_483F and 35S_ter. The yellow line marks the expected ~1.1-kb product, detected in GCabi16 and absent from wild-type (WT) M82. B, binary plasmid positive control. N, no-template control. (B) Relative *abi1-1* transcript abundance in T3 leaves. Expression was normalised to TUBULIN and calculated by the $\Delta\Delta Ct$ method relative to WT M82 (set to 1, dashed line). Bars show means ± SEM for WT M82 ($n = 5$), GCabi20-305 ($n = 6$), GCabi10-198 ($n = 4$) and GCabi16-219 ($n = 7$). Two technical replicates were averaged per biological replicate. All samples were included. (C) Leaf stomatal conductance following control or 50 µM ABA treatment at a photosynthetic photon flux density of approximately 900–1,000 µmol $m^{-2}$ $s^{-1}$. Values are means ± SEM. Each measurement was made on a different plant (two control plants per genotype and three ABA-treated plants per genotype, except GCabi10, with two). Percentage reduction is relative to the mean control conductance of each genotype. The two right-hand columns compare each GCabi line with M82 for conductance after ABA and for the ABA response (control minus ABA, in conductance units). Two-sided Welch–Satterthwaite contrasts were Holm-adjusted across all six comparisons. In a two-way ANOVA, the genotype × ABA interaction was significant across all four genotypes ($F_{3,11} = 8.24$, $P = 0.0037$). No difference in ABA response was detected among the three GCabi lines ($F_{2,11} = 0.56$, $P = 0.586$, joint contrast in the same model). (D) Shoot dry mass at harvest in the irrigated treatment of the greenhouse trial. Leaves generally developed well, although individual leaves or parts of a leaf occasionally wilted during the day even in well-watered GCabi plants. Some affected tissue subsequently dried out and died, which may have contributed to the lower shoot dry mass. Each point represents one plant. Horizontal black bars show genotype means, and error bars indicate ± SEM. Three asterisks indicate adjusted $P < 0.001$ versus wild-type M82 (two-sided Welch’s t-tests with Holm correction across all eight line–M82 comparisons in the three-year dataset).

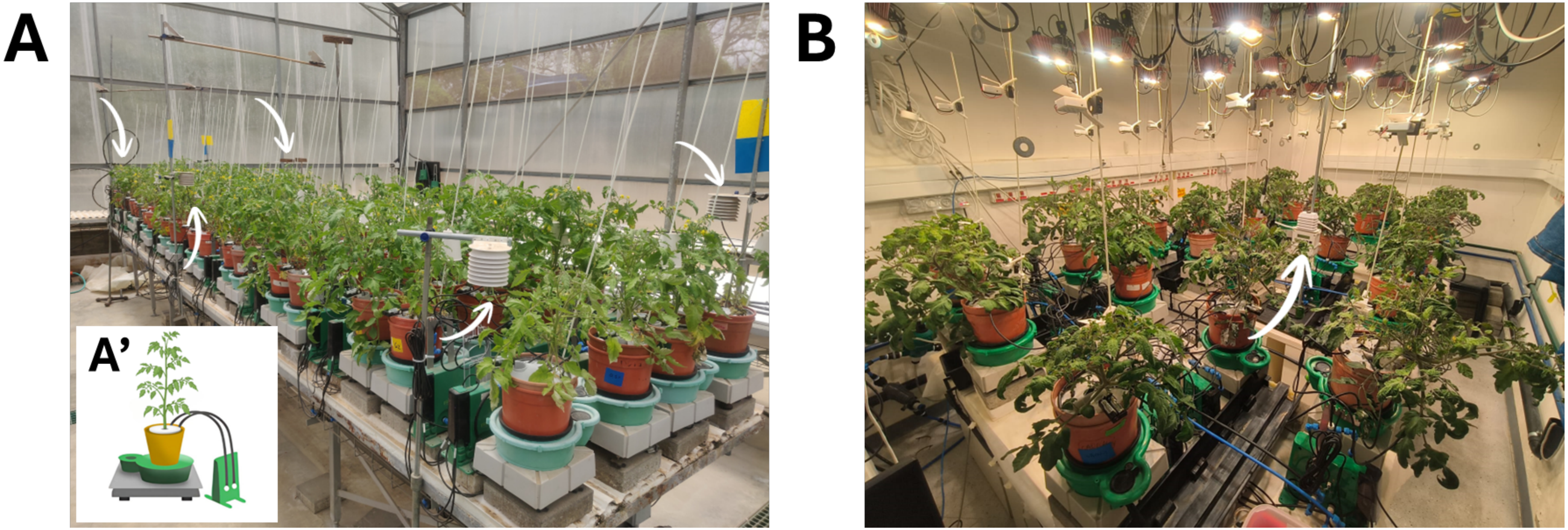

**Supplementary Figure 2. Functional phenotyping systems used in the greenhouse and growth-room experiments**. (A) Experimental setup in the I-Core greenhouse, showing M82 plants (WT and GCabi, randomly distributed) grown on PlantArray lysimeter platforms under semi-controlled conditions. Inset A′ shows a schematic illustration of a single load-cell lysimeter unit (PlantArray, Plant-DiTech), consisting of a high-resolution load cell, a drip-tray reservoir below the pot cover to minimize soil surface evaporation, and an integrated feedback-controlled irrigation module connected to the system controller. (B) Experimental setup in the growth room, showing M82 plants (WT and GCabi, randomly distributed) grown under temperature-controlled conditions on PlantArray lysimeter platforms with artificial lighting. Gray covers placed over the lysimeter units in both environments served as thermal housings, reducing heat load on the load cells and improving measurement accuracy. White arrows in panel A indicate VP-4 weather stations, and the arrow in panel B indicates the WatchDog meteorological unit. An additional WatchDog station was installed in the greenhouse to provide continuous PPFD measurements. This layout enabled continuous acquisition of meteorological variables in parallel with lysimeter-based physiological measurements.

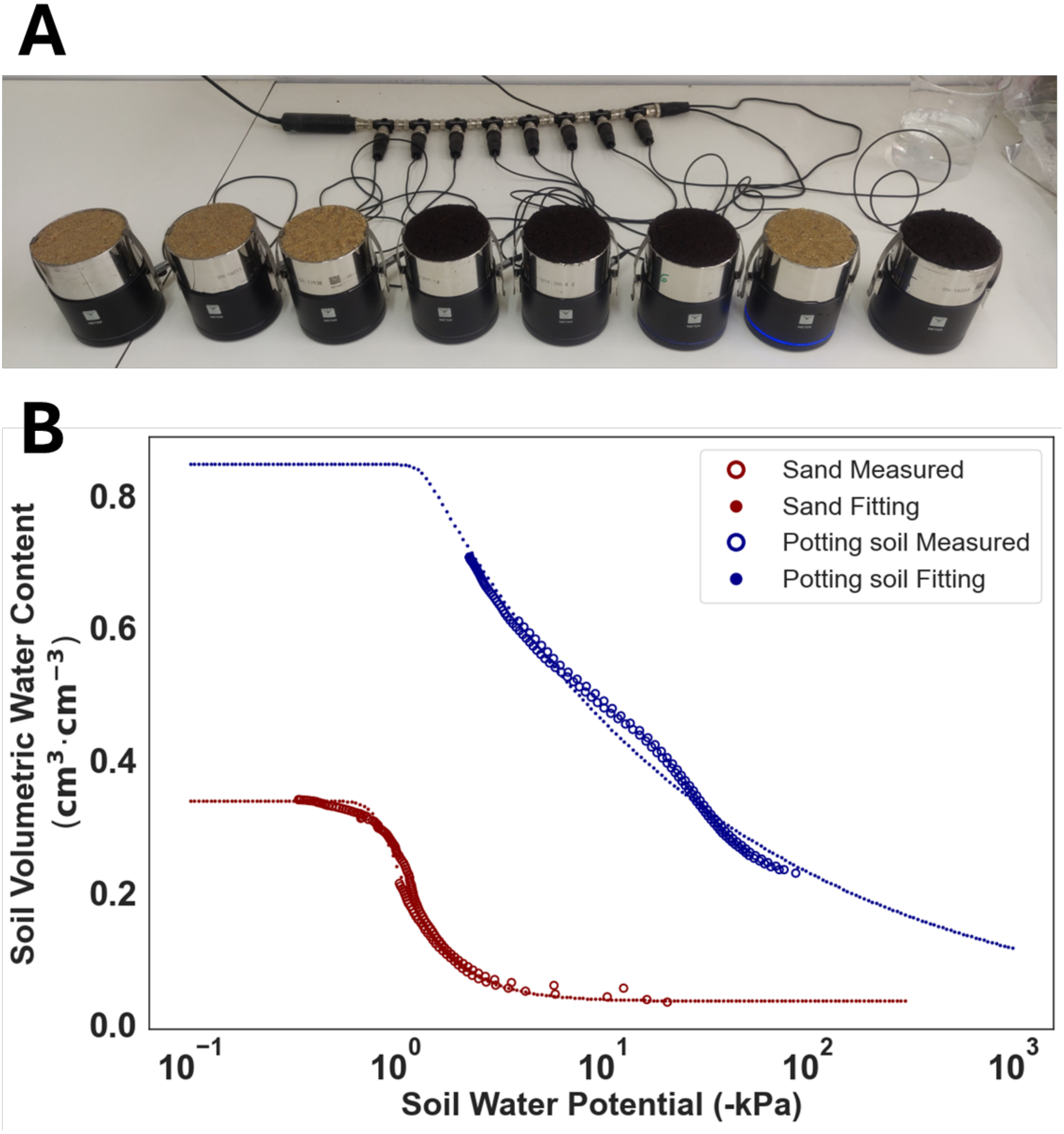

**Supplementary Figure 3. Soil water-retention curves for potting soil and sand.** (A) HYPROP 2 system (METER Group) used to determine soil water-retention curves for coarse sand and potting soil. (B) Relationship between volumetric water content ($\theta$, $cm^3$ $cm^{-3}$) and absolute soil water potential ($\Psi s$, -kPa) for sand and potting soil. Open circles represent measured values, and dotted lines represent fitted van Genuchten curves. Red symbols represent sand, and blue symbols represent potting soil. Each curve was generated from four independent substrate replicates.

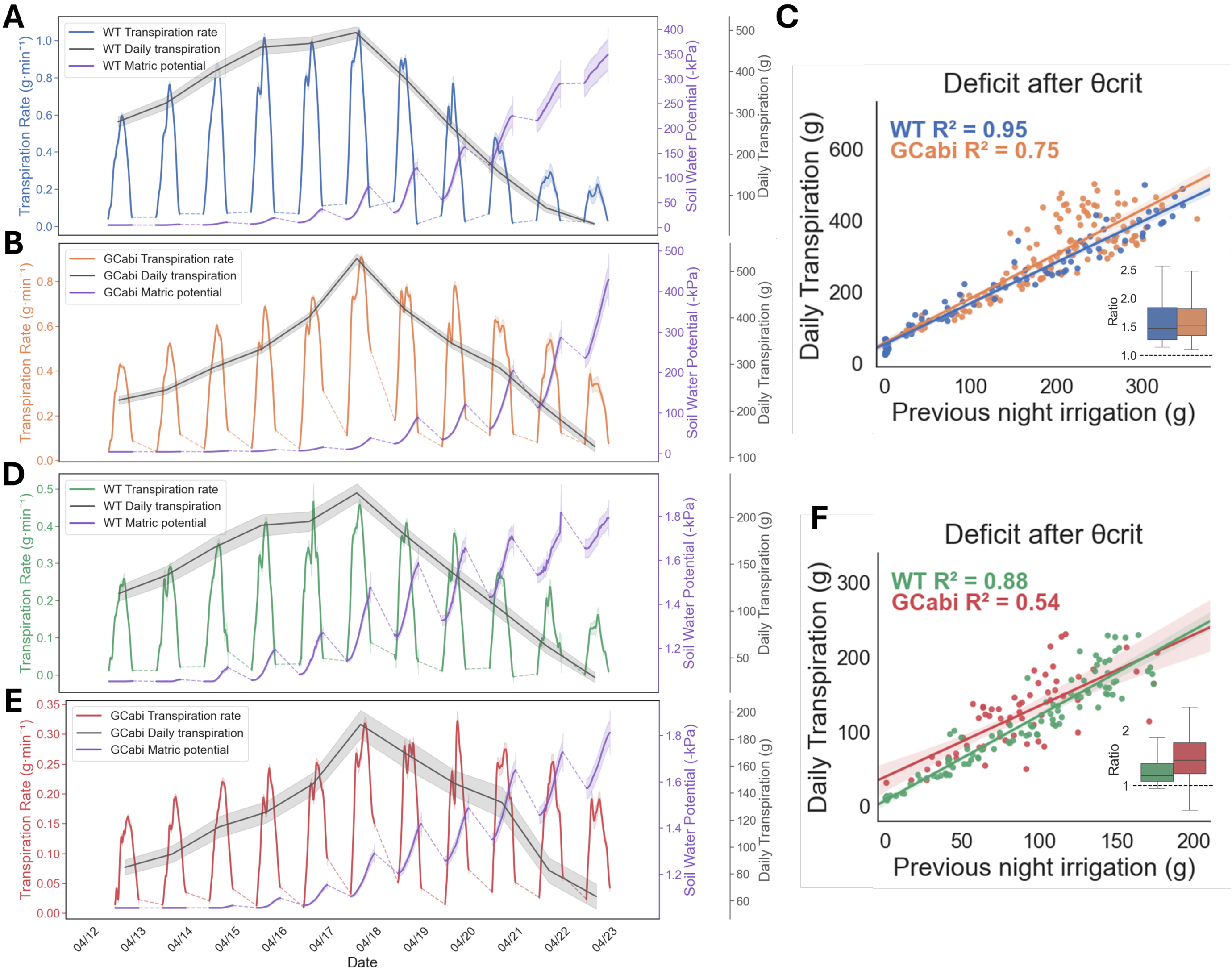

**Supplementary Figure 4. Temporal coordination between transpiration dynamics, daily transpiration, soil water potential, and post-threshold water use during progressive irrigation deficit in the greenhouse experiment.** **(A,B)** Potting-soil treatment: temporal dynamics of transpiration rate, daily transpiration, and soil water potential for WT (A) and GCabi (B). **(C)** Relationship between previous-night irrigation amount and daily transpiration after $\theta_{crit}$ in potting soil. **(D,E)** Sand treatment: temporal dynamics of transpiration rate, daily transpiration, and soil water potential for WT (D) and GCabi (E). **(F)** Relationship between previous-night irrigation amount and daily transpiration after $\theta_{crit}$ in sand. In panels A, B, D, and E, transpiration rate is shown for daytime hours only (06:00–20:00), and daily transpiration is presented as daily totals. Transpiration rate (left y-axis, g $min^{-1}$) was averaged at 3-min intervals across replicate plants, with shaded bands representing mean ± SEM. Daily transpiration (right y-axis, g) was calculated as total water loss per plant per day. Soil water potential (purple line, additional right y-axis, −kPa) is shown as mean ± SEM across the same replicates. Dashed portions of the transpiration-rate and soil-water-potential curves indicate interpolated or non-daytime intervals used to connect consecutive daytime measurements. In panels C and F, points represent individual plant-day observations, and regression lines with shaded confidence bands show genotype-specific relationships. Insets show the ratio between daily transpiration and previous-night irrigation input, with the dashed horizontal line indicating a 1:1 ratio. The strong positive relationships indicate that, after the onset of transpiration decline, daily water use remained closely coupled to the amount of water supplied during the previous night. Sample sizes were n = 21 for WT and n = 29 for GCabi in potting soil, and n = 21 for WT and n = 13 for GCabi in sand.

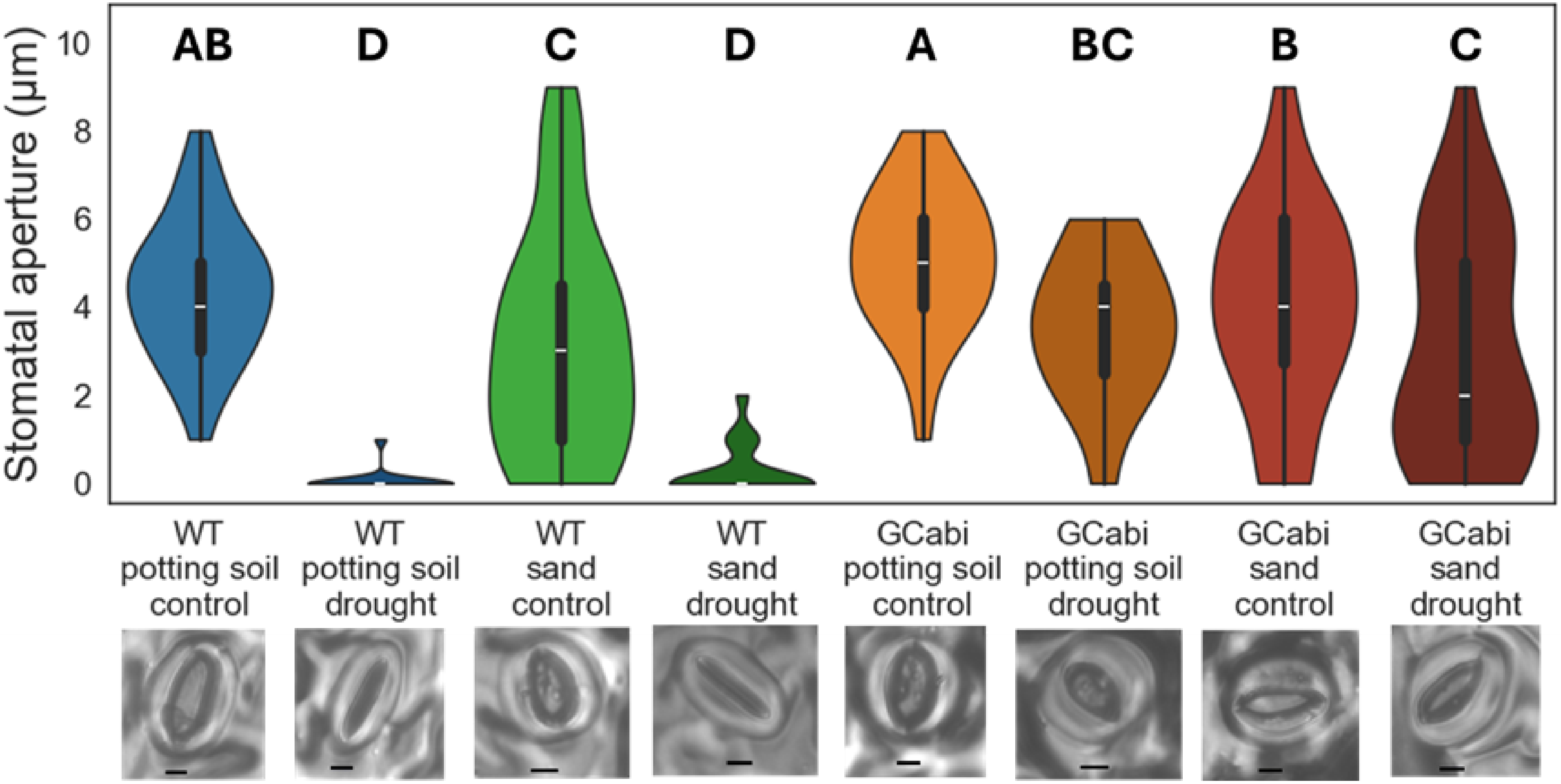

**Supplementary Figure 5. Stomatal aperture responses to drought across genotypes and substrates in the greenhouse experiment.** Stomatal aperture was measured on the abaxial side of leaf imprints collected on 21 April 2024 from WT (M82) and GCabi plants grown in potting soil or sand under control and drought conditions. Violin plots show the distribution of individual stomatal aperture values (μm), with embedded boxplots indicating the median and interquartile range. Representative microscopy images of stomatal imprints are shown below each corresponding treatment. Scale bars, 5 μm. Letters indicate statistical groupings among genotype × substrate × treatment combinations; groups not sharing a letter are significantly different based on one-way ANOVA followed by Tukey-Kramer HSD comparisons ($\alpha = 0.05$). Under control conditions, GCabi stomata tended to exhibit larger apertures than WT, with the clearest genotype separation observed in sand. Drought induced strong stomatal closure in WT across both substrates, with apertures approaching near-complete closure. In contrast, GCabi stomata showed reduced aperture under drought but remained partially open relative to drought-stressed WT. Sample sizes were $n$ = 38, 44, 39, 51, 36, 15, 44, and 35 individual stomata for WT potting-soil control, WT potting-soil drought, WT sand control, WT sand drought, GCabi potting-soil control, GCabi potting-soil drought, GCabi sand control, and GCabi sand drought, respectively.

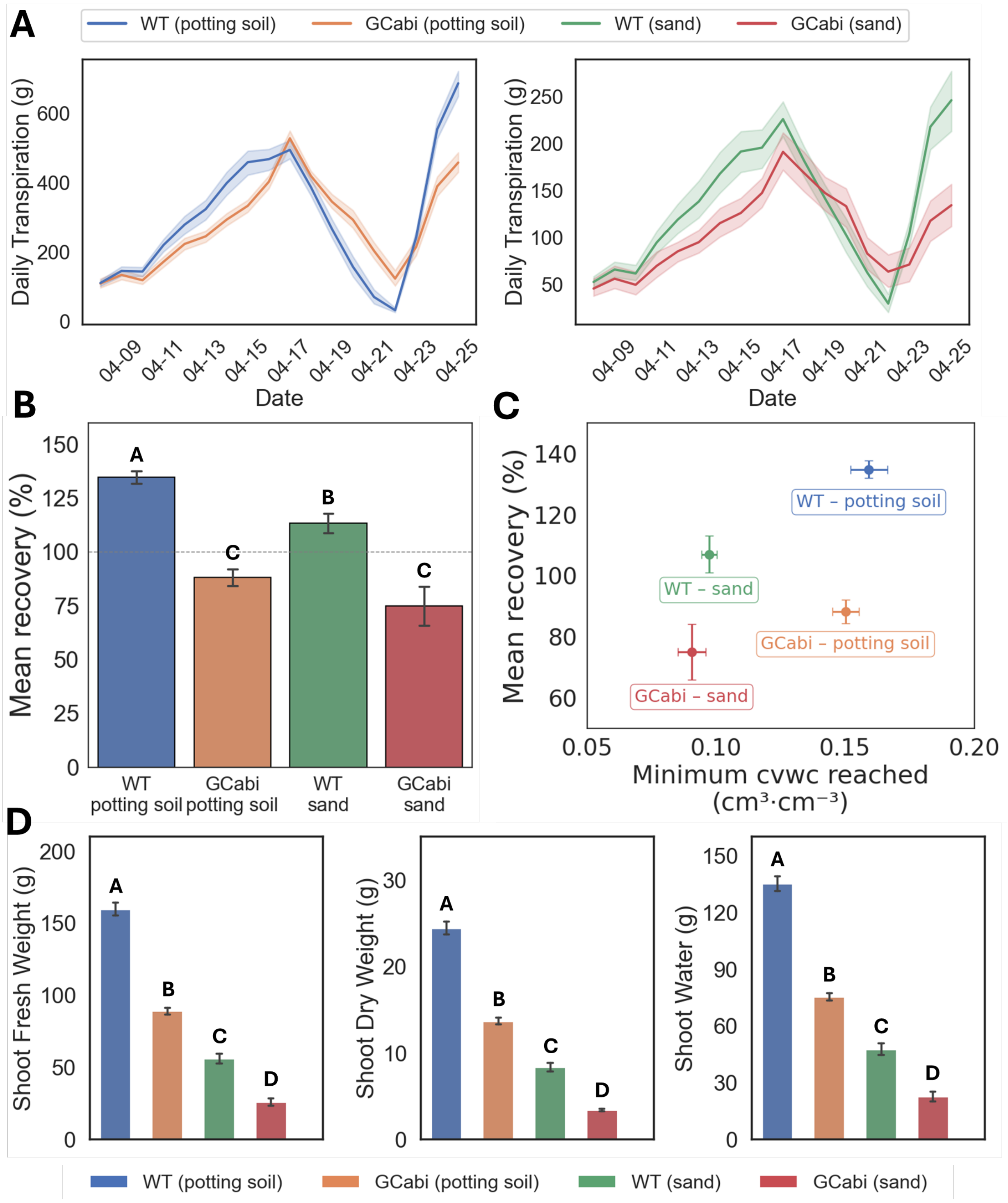

**Supplementary Figure 6. Recovery of transpiration and shoot water-related traits following rewatering in the greenhouse experiment.** (A) Temporal dynamics of daily transpiration before, during, and after the irrigation-deficit period for WT and GCabi plants grown in potting soil (left) and sand (right). Lines represent means ± SEM across replicates. (B) Percentage recovery of daily transpiration relative to pre-deficit values after rewatering for WT and GCabi grown in potting soil and sand. Bars represent means ± SEM. Different letters indicate statistically significant differences among genotype × substrate groups based on one-way ANOVA followed by Tukey-Kramer HSD comparisons, $α = 0.05$. (C) Relationship between mean recovery (%) after rewatering and the minimum CVWC reached during drought for each genotype × substrate combination. Points represent means ± SEM. (D) Shoot fresh weight, shoot dry weight, and absolute shoot water content, calculated as fresh minus dry mass, measured after the recovery period for WT and GCabi grown in potting soil and sand. Bars represent means ± SEM. Different letters indicate statistically significant differences among genotype × substrate groups based on one-way ANOVA followed by Tukey-Kramer HSD comparisons, $α = 0.05$. Sample sizes were WT potting soil, $n = 21$; GCabi potting soil, $n = 29$; WT sand, $n = 19$; GCabi sand, $n = 13$.

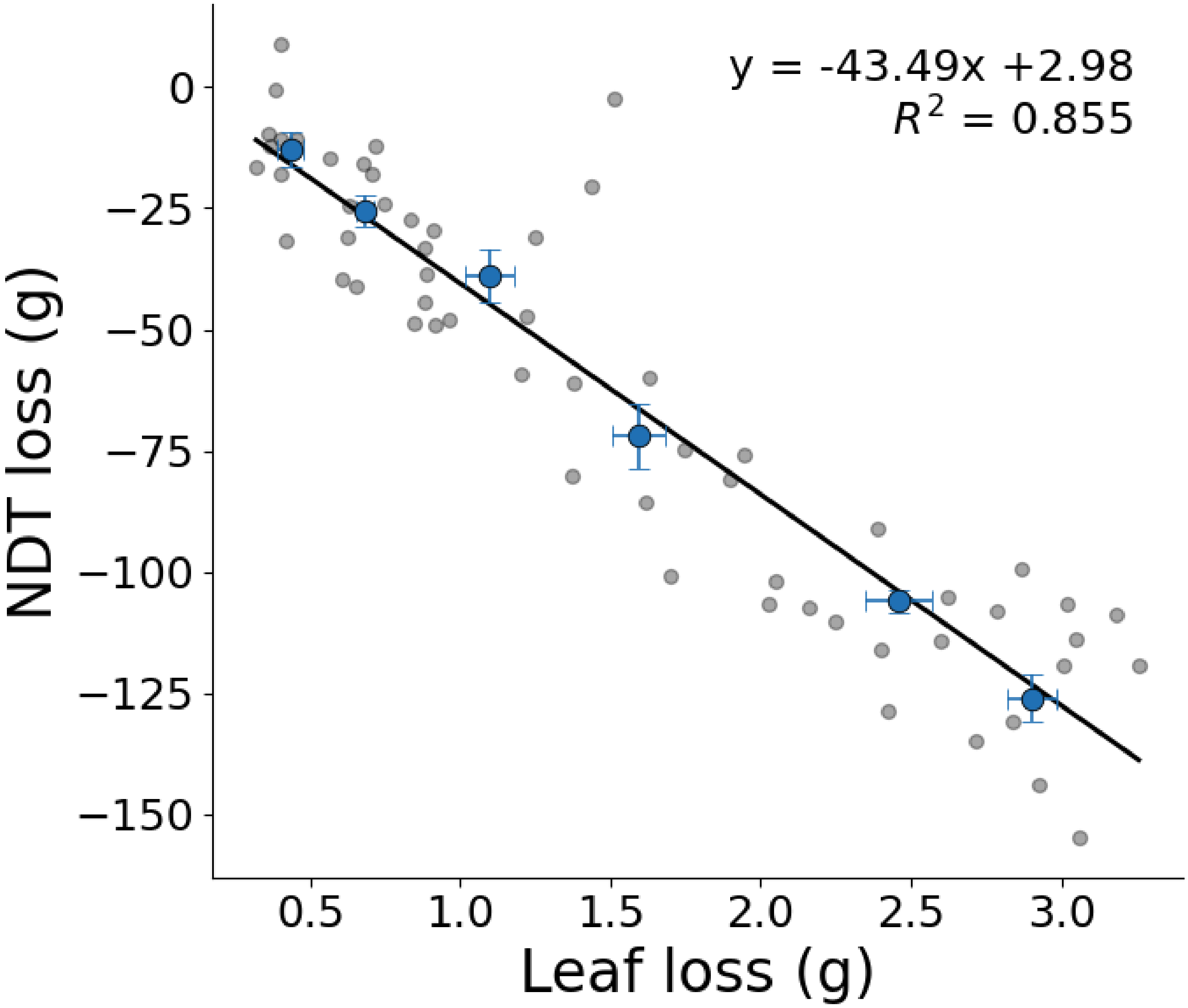

**Supplementary Figure 7. Whole-plant daily transpiration declined linearly with the fresh mass of leaflets removed under non-limiting irrigation.** One to six leaflets were removed from each of five fully expanded leaves per plant. The x-axis shows the total fresh mass of leaflets removed per plant (g). The y-axis shows the change in daily transpiration following leaflet removal (NDT loss, g $H_2O$ $plant^{-1}$ $d^{-1}$), adjusted for the day-to-day change in uncut control plants. Negative values indicate lower transpiration than expected without leaflet removal. Grey dots represent individual plants. Blue circles show the means for the six removal treatments (9–10 plants per treatment), with horizontal and vertical error bars indicating ± SE for leaflet fresh mass and transpiration change, respectively. The solid line shows the linear regression fitted to all 59 individual plants ($R^2 = 0.855$, $P < 0.001$).

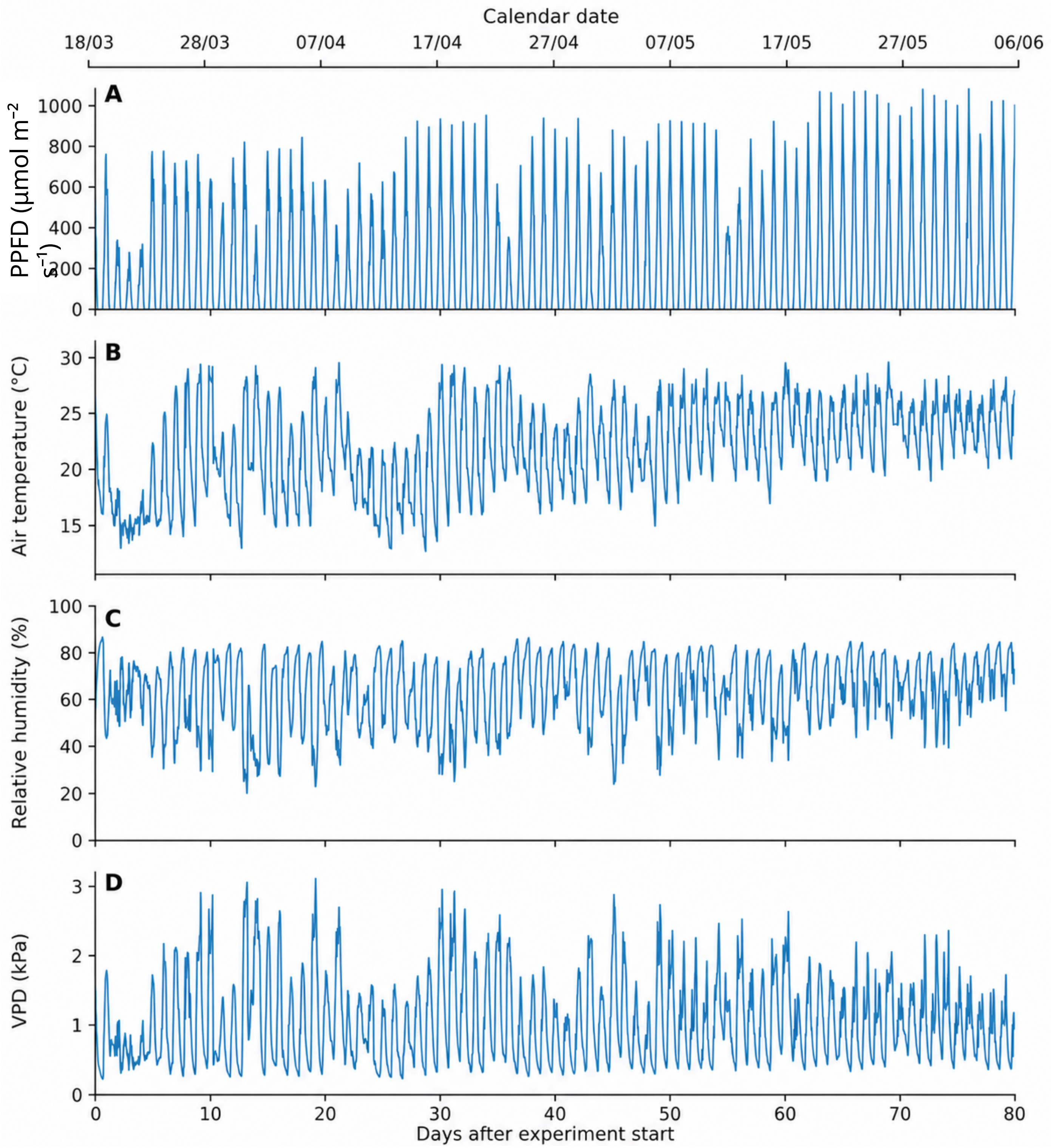

**Supplementary Figure 8**. Environmental conditions during the multi-species fixed-irrigation survey. Time series of greenhouse environmental conditions recorded continuously during the spring-summer multi-species survey, including photosynthetic photon flux density (PPFD), air temperature, relative humidity (RH), and vapor pressure deficit (VPD). Data are shown across the full 80-day survey period in order to encompass the longest-running plant types. The x-axis is presented both as experimental days and corresponding calendar dates. Importantly, as shown in Fig. 9, most plant types were measured within the first approximately 60 days of the experiment, whereas only the slower-growing or lower-transpiring plant types extended beyond this period toward the end of the 80-day record. Environmental variables were recorded by the greenhouse weather station at approximately 3-min intervals.

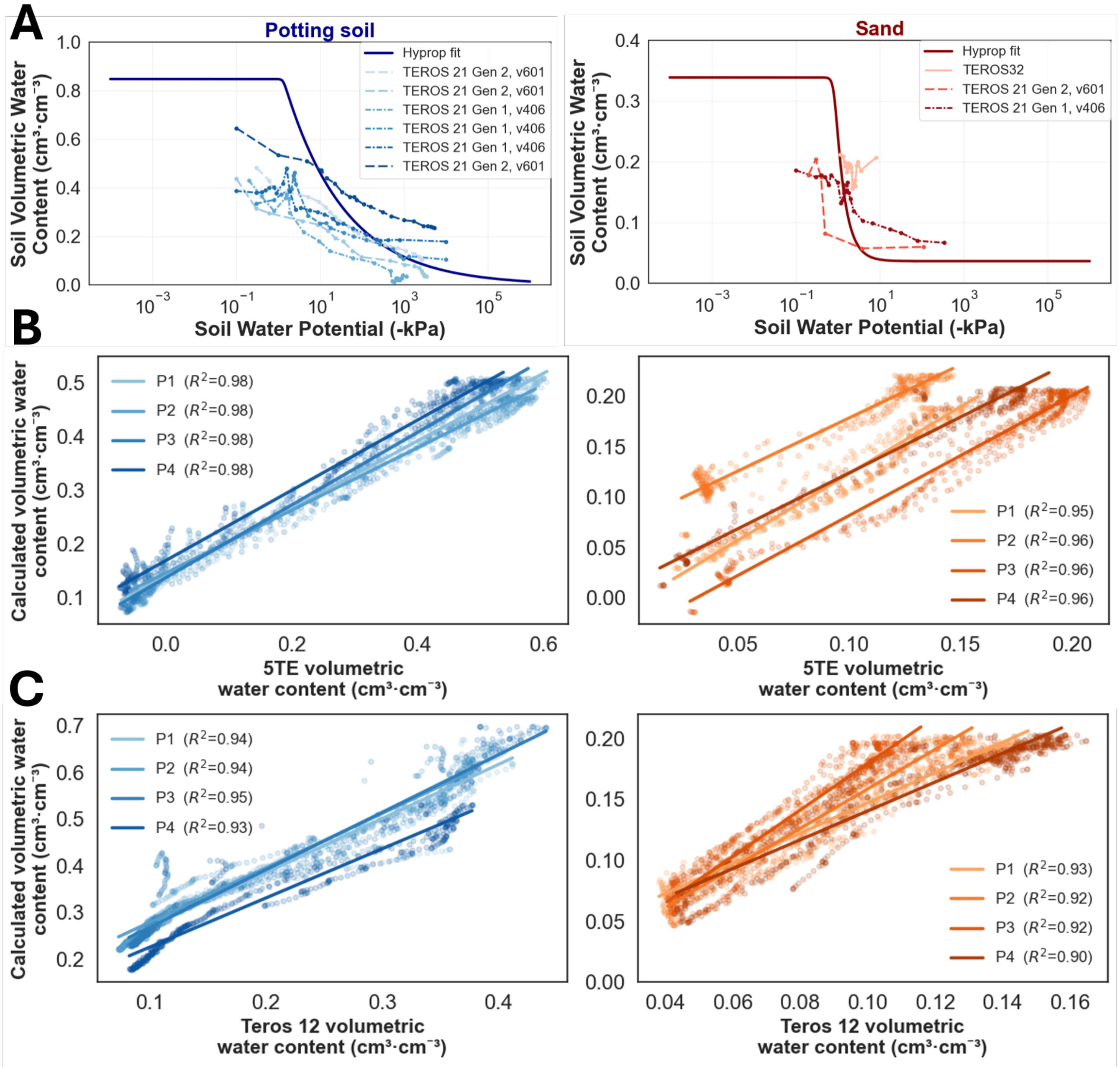

**Supplementary Figure 9. Cross-validation of in situ soil sensor measurements against lysimeter-derived CVWC, highlighting TEROS 21 generation-dependent behavior near saturation.** (A) Relationship between sensor-measured soil water potential and lysimeter-derived calculated volumetric water content (CVWC) across multiple experiments in potting soil and sand. Measurements obtained using TEROS 21 and TEROS 32 water potential sensors were paired with lysimeter-derived CVWC and compared with the substrate specific HYPROP derived water retention curves shown for reference. For TEROS 21, measurements from two sensor generations were included, Gen 1 (v406) and Gen 2 (v601). The correspondence with METER Group indicated that TEROS 21 Gen 1 does not resolve the range between 0 and -10 kPa, whereas Gen 2 can measure closer to saturation. Accordingly, Gen 1 sensors tended to report values near -10 kPa even under well watered conditions, whereas Gen 2 sensors reported values closer to the expected range. Lines represent binned means for individual sensors or experiments. The spread among sensor trajectories reflects variability expected from in situ soil sensing, including sensor type, sensor generation, local installation conditions, hydraulic contact with the substrate, and local substrate heterogeneity. Although individual sensor trajectories did not strictly follow the HYPROP derived retention curves, their aggregated behavior followed the expected substrate specific drying relationships.(B,C) Relationship between sensor derived volumetric water content and lysimeter-derived CVWC across independent experiments. Points represent daytime hourly averaged measurements, and each line corresponds to one representative sensor or plant position. (B) Preliminary tomato experiment using 5TE sensors. (C) Wheat experiment using TEROS 12 sensors. These comparisons show that sensor derived measurements captured the main drying trends and were therefore used for cross validation and trend verification, whereas lysimeter-derived CVWC was used as the primary soil water variable in the main analyses.

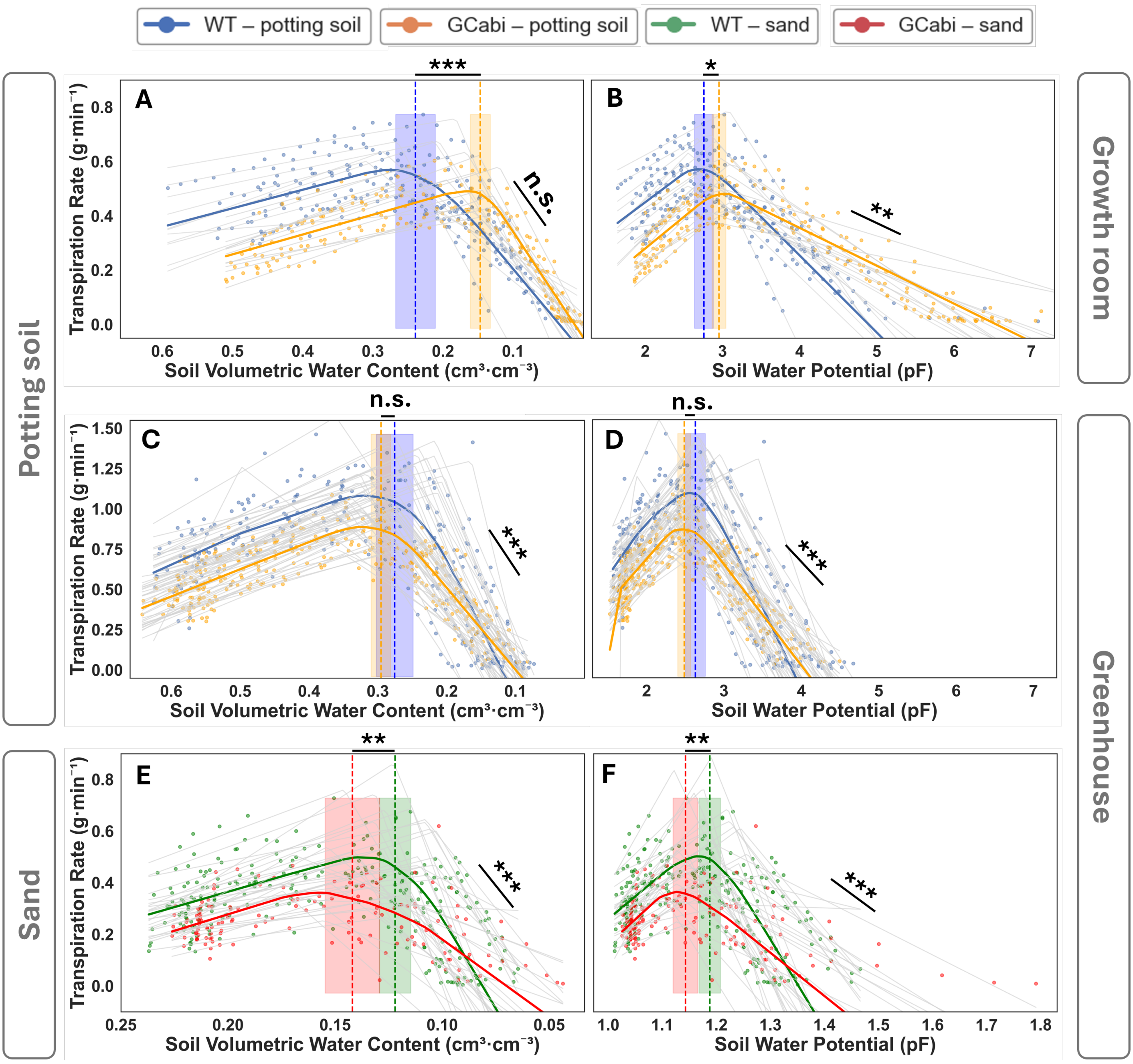

**Supplementary Fig. 10.** Soil-water thresholds and post-breakpoint transpiration decline after correcting CVWC for plant fresh-weight gain. Same analysis and layout as Fig. 3, with CVWC reduced for each plant and day by $(CPW(t) - CPW(\text{first day}))/V_{sub}$ and pF recalculated from the corrected CVWC with the substrate-specific retention curves (Methods S1). (A,B) Growth-room potting soil; (C,D) greenhouse potting soil; (E,F) greenhouse sand. Panels A, C and E show $Tr_{midday}$ against corrected CVWC; B, D and F against corrected pF. Grey lines, individual plant fits; thick lines, group mean fits; dashed lines and shaded bands, mean breakpoint ± 95% CI. In three growth-room plants (two GCabi, one WT), corrected CVWC approached zero, and the corresponding pF values (up to ≈12; seven observations) lie beyond the plotted range in B. These values reflect the steepness of the retention curve near zero water content and should not be read as measured potentials; excluding them did not change the results (post-breakpoint slope $P = 0.009$; $\Psi_{s,crit}$ $P = 0.004$). Sample sizes as in Fig. 3: growth room, WT $n = 11$, GCabi $n = 10$; greenhouse potting soil, WT $n = 25$, GCabi $n = 31$; greenhouse sand, WT $n = 23$, GCabi $n = 13$. Annotations along the post-breakpoint segments indicate genotype differences in post-breakpoint slope; brackets above the panels indicate differences in $\theta_{crit}$ or $\Psi_{s,crit}$ (two-sided t-tests; n.s., not significant; *, $P < 0.05$; **, $P < 0.01$; ***, $P < 0.001$).

| Row | WT n | GCabi n | X variable | Y variable | variable | WT mean | GCabi mean | WT SEM | GCabi SEM | Genotype comparison, P |
|---|---|---|---|---|---|---|---|---|---|---|
| 1 | 11 | 10 | CVWC | Trmidday | Pre-breakpoint slope | -0.76 | -0.75 | 0.08 | 0.05 | 0.90 |
| 2 | 11 | 10 | CVWC | Trmidday | Post-breakpoint slope | 3.36 | 3.96 | 0.47 | 0.26 | 0.29 |
| 3 | 11 | 10 | CVWC | Trmidday | θcrit | 0.28 | 0.16 | 0.01 | 0.01 | **< 0.001** |
| 4 | 11 | 10 | CVWC | Trmidday | Trmidday at breakpoint | 0.6 | 0.52 | 0.03 | 0.03 | **0.041** |
| 5 | 11 | 10 | CVWC | Trmidday | RMSE | 0.03 | 0.03 | 0 | 0 | - |
| 6 | 11 | 10 | CVWC | Trmidday | $R^2$ | 0.95 | 0.95 | 0.01 | 0.01 | - |
| 7 | 11 | 10 | Ψs (pF) | Trmidday | Pre-breakpoint slope | 0.24 | 0.24 | 0.03 | 0.01 | 0.93 |
| 8 | 11 | 10 | Ψs (pF) | Trmidday | Post-breakpoint slope | -0.42 | -0.19 | 0.05 | 0.02 | **0.001** |
| 9 | 11 | 10 | Ψs (pF) | Trmidday | Ψscrit | 2.65 | 2.99 | 0.07 | 0.04 | **< 0.001** |
| 10 | 11 | 10 | Ψs (pF) | Trmidday | Trmidday at breakpoint | 0.61 | 0.52 | 0.03 | 0.02 | **0.035** |
| 11 | 11 | 10 | Ψs (pF) | Trmidday | RMSE | 0.02 | 0.03 | 0 | 0 | - |
| 12 | 11 | 10 | Ψs (pF) | Trmidday | $R^2$ | 0.96 | 0.96 | 0.01 | 0.01 | - |

**Supplementary Table 1.** Plant-level piecewise-regression parameters for midday transpiration rate (Trmidday) as a function of calculated volumetric water content (CVWC, θ) or soil water potential (Ψs), expressed on the logarithmic pF scale, in the growth-room experiment. Values are means ± SEM across individual plants. The fitted change point defines the transpiration breakpoint; $θ_{crit}$ or $Ψs_{crit}$ denotes its x-coordinate along the corresponding soil-water axis, and Trmidday at breakpoint denotes its y-coordinate. Pre-breakpoint and post-breakpoint slopes describe the fitted transpiration trajectories before and after this change point. RMSE and $R^2$ describe the goodness of fit of the individual piecewise regressions and were not statistically compared. WT, n = 11; GCabi, n = 10. p-values indicate genotype comparisons for each fitted parameter using two-sided t-tests.

| Row | SoilType | X variable | Y variable | variable | WT n | GCabi n | WT mean | GCabi mean | WT SEM | GCabi SEM | Genotype comparison, P |
|---|---|---|---|---|---|---|---|---|---|---|---|
| 1 | potting soil | CVWC | Trmidday | Pre-breakpoint slope | 25 | 31 | -2.08 | -1.76 | 0.31 | 0.08 | 0.29 |
| 2 | potting soil | CVWC | Trmidday | Post-breakpoint slope | 25 | 31 | 9.14 | 5.28 | 0.61 | 0.22 | **< 0.001** |
| 3 | potting soil | CVWC | Trmidday | θcrit | 25 | 31 | 0.31 | 0.31 | 0.01 | 0.01 | 0.63 |
| 4 | potting soil | CVWC | Trmidday | Trmidday at breakpoint | 25 | 31 | 1.21 | 0.97 | 0.04 | 0.02 | **< 0.001** |
| 5 | potting soil | CVWC | Trmidday | RMSE | 25 | 31 | 0.07 | 0.04 | 0.01 | 0 | - |
| 6 | potting soil | CVWC | Trmidday | $R^2$ | 25 | 31 | 0.96 | 0.94 | 0.01 | 0.01 | - |
| 7 | potting soil | Ψs (pF) | Trmidday | Pre-breakpoint slope | 25 | 31 | 0.77 | 0.62 | 0.13 | 0.03 | 0.24 |
| 8 | potting soil | Ψs (pF) | Trmidday | Post-breakpoint slope | 25 | 31 | -1.28 | -0.73 | 0.06 | 0.03 | **< 0.001** |
| 9 | potting soil | Ψs (pF) | Trmidday | Ψscrit | 25 | 31 | 2.51 | 2.44 | 0.06 | 0.03 | 0.28 |
| 10 | potting soil | Ψs (pF) | Trmidday | Trmidday at breakpoint | 25 | 31 | 1.24 | 0.96 | 0.03 | 0.02 | **< 0.001** |
| 11 | potting soil | Ψs (pF) | Trmidday | RMSE | 25 | 31 | 0.07 | 0.04 | 0.01 | 0 | - |
| 12 | potting soil | Ψs (pF) | Trmidday | $R^2$ | 25 | 31 | 0.95 | 0.94 | 0.01 | 0.01 | - |
| 13 | sand | CVWC | Trmidday | Pre-breakpoint slope | 23 | 13 | -2.54 | -2.6 | 0.22 | 0.37 | 0.88 |
| 14 | sand | CVWC | Trmidday | Post-breakpoint slope | 23 | 13 | 14.77 | 6.13 | 1.25 | 0.61 | **< 0.001** |
| 15 | sand | CVWC | Trmidday | θcrit | 23 | 13 | 0.13 | 0.15 | 0 | 0.01 | 0.06 |
| 16 | sand | CVWC | Trmidday | Trmidday at breakpoint | 23 | 13 | 0.54 | 0.4 | 0.03 | 0.03 | **0.005** |
| 17 | sand | CVWC | Trmidday | RMSE | 23 | 13 | 0.04 | 0.04 | 0 | 0 | - |
| 18 | sand | CVWC | Trmidday | $R^2$ | 23 | 13 | 0.89 | 0.78 | 0.02 | 0.04 | - |
| 19 | sand | Ψs (pF) | Trmidday | Pre-breakpoint slope | 23 | 13 | 1.9 | 2 | 0.22 | 0.27 | 0.78 |
| 20 | sand | Ψs (pF) | Trmidday | Post-breakpoint slope | 23 | 13 | -4.58 | -1.92 | 0.49 | 0.21 | **< 0.001** |
| 21 | sand | Ψs (pF) | Trmidday | Ψscrit | 23 | 13 | 1.16 | 1.13 | 0.01 | 0.01 | **0.0498** |
| 22 | sand | Ψs (pF) | Trmidday | Trmidday at breakpoint | 23 | 13 | 0.56 | 0.41 | 0.03 | 0.03 | **0.004** |
| 23 | sand | Ψs (pF) | Trmidday | RMSE | 23 | 13 | 0.04 | 0.04 | 0 | 0 | - |
| 24 | sand | Ψs (pF) | Trmidday | $R^2$ | 23 | 13 | 0.88 | 0.77 | 0.02 | 0.03 | - |

**Supplementary Table 2.** Plant-level piecewise-regression parameters for midday transpiration rate (Trmidday) as a function of calculated volumetric water content (CVWC, θ) or soil water potential (Ψs), expressed on the logarithmic pF scale, in the greenhouse experiment. Piecewise linear regressions were fitted separately for each plant. Values are means ± SEM of fitted parameters for WT and GCabi plants grown in potting soil or sand. The fitted change point defines the transpiration breakpoint; $θ_{crit}$ or $Ψs_{crit}$ denotes its x-coordinate along the corresponding soil-water axis, and Trmidday at the breakpoint denotes its y-coordinate. Pre-breakpoint and post-breakpoint slopes describe the fitted transpiration trajectories before and after the change point. RMSE and $R^2$ describe goodness of fit and were not statistically compared. P-values indicate genotype comparisons within each substrate and soil-water variable using two-sided t-tests. Sample sizes were WT potting soil, n = 25; GCabi potting soil, n = 31; WT sand, n = 23; and GCabi sand, n = 13. **Plants with technical failures or without a breakpoint within the measurement window were not fitted (Methods S1).**

| Plant group | Sand | | | Soil | | | Recovery rate | |
|---|---|---|---|---|---|---|---|---|
| | **Usage** | **95% CI** | ***n*** | **Usage** | **95% CI** | ***n*** | **Sand** | **Soil** |
| Jerusalem Pine | 1.03 | 0.91–1.15 | 5 | 1.04 | 0.80–1.27 | 5 | 13.79 | 25.90 |
| Totem Cypress | 1.01 | 0.99–1.03 | 5 | 1.04 | 1.00–1.08 | 5 | 11.25 | 29.30 |
| Palm | 1.06 | 1.03–1.10 | 5 | 1.13 | 1.12–1.15 | 4 | 29.17 | 47.33 |
| Corn | 1.02 | 1.01–1.04 | 5 | 1.09 | 1.00–1.17 | 4 | 42.60 | 54.99 |
| Sorghum | 0.93 | 0.85–1.00 | 5 | 0.98 | 0.97–0.99 | 5 | 8.60 | 13.25 |
| Wheat | 1.15 | 0.91–1.40 | 5 | 1.08 | 0.80–1.37 | 5 | – | – |
| Wild Wheat | 1.05 | 0.99–1.11 | 5 | 1.01 | 0.37–1.66 | 4 | – | – |
| Lettuce | 1.02 | 1.01–1.04 | 4 | 1.05 | 1.00–1.11 | 4 | 39.08 | 57.19 |
| Sunflower | 1.01 | 0.99–1.02 | 5 | 1.03 | 0.94–1.11 | 5 | 26.49 | 31.59 |
| Michal Clementine | 1.04 | 0.97–1.10 | 5 | 1.05 | 1.00–1.10 | 5 | 50.03 | 49.99 |
| Red Grapefruit | 1.11 | 0.85–1.36 | 5 | 1.06 | 0.96–1.17 | 5 | 40.75 | 60.04 |
| Myrtle | 1.01 | 0.94–1.08 | 5 | 1.02 | 0.98–1.06 | 5 | 46.73 | 62.75 |
| Cucumber | 1.05 | 0.93–1.16 | 5 | 1.06 | 0.93–1.19 | 5 | 17.11 | 17.94 |
| Tomato M82 | 0.98 | 0.95–1.01 | 4 | 1.00 | 0.99–1.02 | 5 | 117.67 | 250.18 |
| Asplenium Fern | 1.00 | 0.96–1.04 | 4 | 0.94 | 0.34–1.54 | 4 | – | – |
| Boston Fern | 0.99 | 0.97–1.02 | 5 | 1.02 | 1.00–1.04 | 5 | 15.42 | 34.48 |

**Supplementary Table 4. Ratio of cumulative transpiration to water added (Usage) and Transpiration recovery rate, by plant group and substrate**. Usage is the ratio of cumulative transpiration to the water added to the pot over the same seven days; daily water added was calculated as the RDT Morning weight that day minus the RDT Evening weight from the previous day. Values are means with 95% confidence intervals (CI; t distribution, $n - 1$ degrees of freedom); n is the number of pots analyzed. Of 155 pots, three were excluded: two plants that were fruiting during the measurement window (Corn, soil; Wild Wheat, soil) and one pot with only six valid days (Palm, soil). Species are listed in the phylogenetic order of Figure 9. For each plant type and substrate, we calculated recovery rate (mL $d^{-2}$) by subtracting the irrigation reference (50 or 100 mL $d^{-1}$, as specified in Methods S1) from the mean daily transpiration across pots over four consecutive measurement dates, then dividing by the three-day interval. A dash indicates that the recovery rate could not be estimated. Wheat and wild wheat had completed their life cycle before rewatering. In Asplenium fern, transpiration was low during deficit irrigation and showed no clear increase after rewatering, consistent with only mild water stress.
